# Partial and modular design of protein binders with PartialCraft

**DOI:** 10.64898/2026.12.07.771309

**Authors:** Benjamin Silke, Dylan Silke, Isabelle S. Lucet, John Silke, Simon J. Williams, Joshua M. Hardy

**Affiliations:** Research School of Biology, The Australian National University, Acton, ACT, Australia; The Walter and Eliza Hall Institute of Medical Research, Parkville, VIC, Australia; University of Melbourne, Department of Medical Biology, Parkville, VIC, Australia

## Abstract

Protein-protein interactions are critical for the correct functioning and regulation of many cellular processes. Perturbing known biological interfaces to modulate regulation or the design of protein binders that can mimic these interactions has substantial therapeutic, diagnostic and biotechnology value. Current AI protein design methods can be categorised into hallucination, diffusion or protein language models. Diffusion models are less computationally taxing than hallucination models and they are more commonly applied in protein design pipelines (e.g. RFdiffusion, BoltzGen). However, substantial empirical success was demonstrated using AlphaFold2-Multimer to perform hallucination of protein binders, culminating in the release of the state-of-the-art *de novo* binder design tool, BindCraft, in late 2025. In parallel, successful binder redesign has been demonstrated through the partial diffusion of known binders or utilisation of scaffold-based approaches. Such approaches can improve binding affinity of binders or provide a scaffold improving downstream success. Here, we present *PartialCraft*, an extension of BindCraft which leverages AlphaFold2 backpropagation to perform hallucination and can perform motif scaffolding around a peptide, binder re-design, and redesign of a known biological interface. We benchmarked PartialCraft against different targets and demonstrated it performed comparably or better than state of the art design tools. We also analysed the impact of commonly used stochastic filters and demonstrated non-deterministic filters can erroneously accept or discard binders at random. Finally, we analysed the impact of bias to drive biochemical and biophysical qualities and created the standalone package NudgeMPNN, a modification of ProteinMPNN, to enable steering of designs.

## Introduction

Protein-protein interactions modulate many cellular processes. The design of specific protein binders or modification of known biological interfaces therefore has substantial therapeutic value and potential for biotechnologies (Vázquez Torres et al. 2025). Traditional methods (such as immunisation and antibody library screening) to generate binders are often laborious, costly and can lack precise control over binding site (Wang et al. 2024; Zhang et al. 2024). While computational protein design offers an attractive alternative for binder design, many methods have extremely low experimental success rates and therefore require the laborious expression and evaluation of many designs in the laboratory (Cao et al. 2022; Bennett et al. 2023; Pacesa et al. 2025; Butcher et al. 2026). While meaningful progress has been made toward a one design, one binder approach, in which only a handful of filter-passing designs need to be screened experimentally to identify high-affinity binders, success has proven to be highly target dependent (Pacesa et al. 2025; Xi et al. 2026; Zhu et al. 2026).

Protein design pipelines can broadly be distinguished by their underlying architecture: diffusion (such as BoltzGen and RFdiffusion (Watson et al. 2023; Bennett et al. 2024; Stark et al. 2025)), hallucination (BindCraft (Pacesa et al. 2025)) and protein language models (ESM-2/ ESM-3; (Lin et al. 2023; Hayes et al. 2025)). Protein language models have substantially lower computational costs but empirical evidence suggests that structure-sequence co-design methods using hallucination or diffusion have higher success rates (Cotet et al. 2025). While diffusion models are often faster and require less compute per design, BindCraft instead used backpropagation through AlphaFold2 (AF2) for binder design (Pacesa et al. 2025). However, *de novo* protein design is rarely limited by the time taken to generate putative binders, but by the labour-intensive expression, purification and *in vitro/vivo* screening process (Qian et al. 2026). As a result, experimental success rate per design is more important than raw generation speed.

Indeed, BindCraft reported high experimental success rates of 10 to 100 percent across twelve targets, as well as winning a community EGFR binder competition (Cotet et al. 2025; Pacesa et al. 2025). Pacesa *et al*. attribute some of their success to BindCraft’s direct use of AF2 for design (Pacesa et al. 2025). Notably, BindCraft achieves this largely by chaining the existing tools ColabDesign, ProteinMPNN and PyRosetta. ColabDesign provides the differentiable interface to AF2-Multimer (an extension of AF2 for protein complexes). ProteinMPNN provides sequence design to improve solubility and expression and PyRosetta is used for structure relaxation and scoring (Evans et al. 2021; Dauparas et al. 2022; Ovchinnikov et al. 2025). MPNNsol is a version of ProteinMPNN retrained exclusively on soluble proteins which reduces surface hydrophobic residues (Goverde et al. 2024). For the binder backbone, solubility is therefore enhanced across the whole binder simultaneously. ProteinMPNN and MPNNsol are critical for the success of the BindCraft, and many other design pipelines as often initial designs are poorly soluble (Wicky et al. 2022; Pacesa et al. 2025; Silke et al. 2026).

Partial design, in which a known motif or backbone is held fixed while the surrounding structure is generated, is possible with a range of diffusion models (Watson et al. 2023; Stark et al. 2025). Partial design has proved effective for improving affinity and biophysical properties (Cotet et al. 2025). In the 2025 Adaptyv EGFR binder competition, the protein engineering company Cradle mutated the framework regions of an scFv-formatted cetuximab while preserving the CDRs, achieving a K_D_ of 1.21 nM, roughly eight times lower than the scFv cetuximab control (9.94 nM) (Cotet et al. 2025; Bixby et al. 2026). Partial design is also attractive because reusing an established binding motif may allow fewer off target or immunogenic responses than a fully *de novo* scaffold (Fernández-Quintero et al. 2024; Kenlay et al. 2025; Bennett et al. 2026; Halbwedl et al. 2026). Furthermore, the opportunity for partial design-based optimisation exists in peptide-mediated binders, as binding is often mediated by a short linear motif. Scaffolding a larger, higher-affinity binder around a motif to improve affinity, while preserving the peptide interaction is therefore a promising therapeutic design strategy. Within hallucination models, constrained and partial hallucination approaches have been implemented in programs such as RoseTTAFold and ColabDesign via AF2 backpropagation for a monomeric protein chain (Wang et al. 2022; Ovchinnikov et al. 2025). However, these approaches were not developed for binder design, and the motif scaffolding functionality is not available within the state-of-the-art tool BindCraft. As AF2 backpropagation and target-protein flexibility are also cited as important for the success of BindCraft, we reasoned that motif-scaffolding functionality which leverages the same design pipeline may be effective (Pacesa et al. 2025). Accounting for target flexibility may improve capturing binding-induced structural changes required or perturbations of the protein within the cell.

Motivated by the parallel successes of BindCraft, and partial protein design we extended BindCraft to support partial design, building a new tool, PartialCraft. PartialCraft can hold a user-specified motif fixed while hallucinating the surrounding scaffold and interface or redesign an entire binder or unique interface. PartialCraft was refactored from BindCraft and similarly uses AF2 backpropagation, ProteinMPNN sequence optimisation and further confidence-based filtering. To further the democratisation of computational protein design, our refactor ensured PartialCraft was easy to modify and for other researchers to add novel capabilities, had a complete testing suite, and retained all the original functionality of BindCraft. The pipeline is built from modular components, so individual design objectives, loss terms and filters can be swapped or introduced with minimal modification. In addition, we also separated our changes to ProteinMPNN to an independent tool, NudgeMPNN, so users can add this to their design pipelines independently. PartialCraft supports both motif scaffolding and partial hallucination of a protein, alongside the original functionality of *de novo* binder design. We also integrated PartialCraft into the Nextflow binder design pipeline ProteinDJ to support high-performance computing enabled design campaigns.

## Results

### PartialCraft is a modular tool for partial protein design

BindCraft is implemented as a single procedural script which interleaves the design loop, scoring and filtering (Pacesa et al. 2025). We first refactored BindCraft into a class-based architecture that separates these concerns and allows easy modification of each stage. Our new configuration is handled by a single typed interface, replacing the previously monolithic settings files and allowing invalid parameter combinations to be caught prior to design logic. Additionally, binder generation logic is now encapsulated in a single class that is independent of downstream ProteinMPNN sequence optimisation and structural filtering. Critically, this separation provides a single location for defining new loss terms. Next, we extended the underlying logic of ColabDesign to allow us to constrain regions on a putative binder in pose with a target and perform chain extension. PartialCraft allows both the redesign of defined contigs in a larger scaffold, inpainting from a defined scaffold, or motif scaffolding hallucination around a motif (**Figure 1**). PartialCraft can be used to build a larger scaffold around a starting peptide or motif, redesign a complete binder, and also to redesign an established biological interface to improve binding (**Figure 1**).

**Figure 1:**
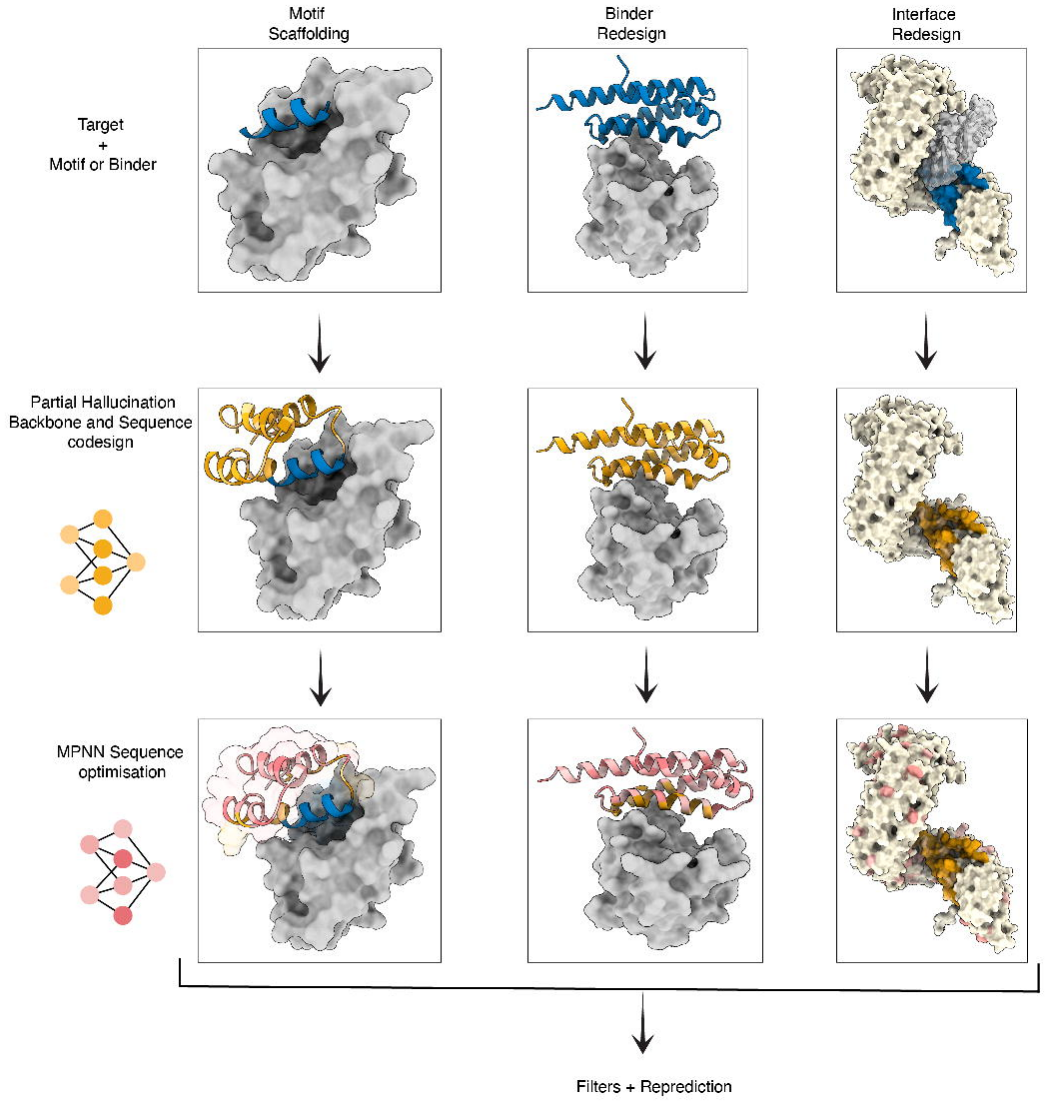
PartialCraft supports motif scaffolding or binder and interface redesign. Each column illustrates different uses of PartialCraft: motif scaffolding (left), binder redesign (middle) and biological interface redesign (right). Three illustrative example targets are shown as MDM2-p53 Helix (left; PDB ID 1YCR (Kussie et al. 1996)), MoNUDIX with *de novo* Binder (Middle, MoNUDIX Structure PDB ID: 8SXS (McCombe et al. 2025)), I-MM with Avr1 (Right, Predicted structure of I-MM and Avr1 with Avr1 Structure as template PDB ID: 7T6A (Yu et al. 2024)). Top row, the input target surface (grey) with the fixed motif or binder (blue). Middle row, partial hallucination co-designs backbone and sequence around the fixed region (orange). Bottom row, ProteinMPNN optimises the sequence (pink). All three modes pass through the same filtering and structure prediction evaluation. Variation in pink and orange intensity for different residues is illustrative of the hallucination of residues. The target in the far-right panel hallucination and MPNN sequence optimisation frames is hidden so the hallucinated interface is visible. Structures were rendered in ChimeraX for illustrative purposes.

Hallucination or AF2 backpropagation protein design relies upon the instantiation of a random sequence of amino acids which can then be optimised towards a solution guided by loss functions (**Figure 2**). To expand BindCraft to allow motif scaffolding, we froze the initial motif or scaffold sequence and structure and added functionality to hallucinate extensions to the terminals of the motif, or within the framework (**Figure 2A; Supplementary Figure 1**). PartialCraft searches through the continuously represented sequence space in the logits and softmax stage minimising loss during the design of the backbone (**Figure 2B**). Then, PartialCraft uses discrete representations of amino acids in the greedy and PSSM stages of the hallucination steps. To allow motif-scaffolding, we enabled the freezing of the motif or scaffold region, which can then be isolated from the loss during the design run (**Figure 2C**). We have used the software architectural flexibility to implement a range of new functionality, such as additional loss functions and an off-epitope parameter loss function that steers the binder away from specified regions of the target. However, when we initially implemented new loss functions, we noticed that the impact of new loss functions had a negligible impact and did not steer the designs as the magnitude of the function was too low. Therefore, we initially implemented loss normalisation to account for the addition of new loss functions (**Figure 2D**). A substantial component of the loss function in BindCraft is the ipTM (interface predicted Template Modelling) score, which is commonly used as a binary predictor of binding and an often-cited computational filter (Pacesa et al. 2025). However, other metrics, like ipSAE (interaction prediction Score from Aligned Errors) and actifpTM (actual interface predicted TM-score) have been demonstrated to better discriminate between binding and false positive protein complexes (Dunbrack 2025; Overath et al. 2025; Varga et al. 2025). To understand if using a distinct metric, such as ipSAE (Dunbrack 2025) or actifpTM (Varga et al. 2025) would improve design runs, we added these terms as loss functions, but we observed no observable change in the resulting filter passing from using these loss functions (**Supplementary Figure 2**). It remains possible that these functions impact downstream experimental success, so they have been retained in PartialCraft and can be added to design campaigns.

**Figure 2:**
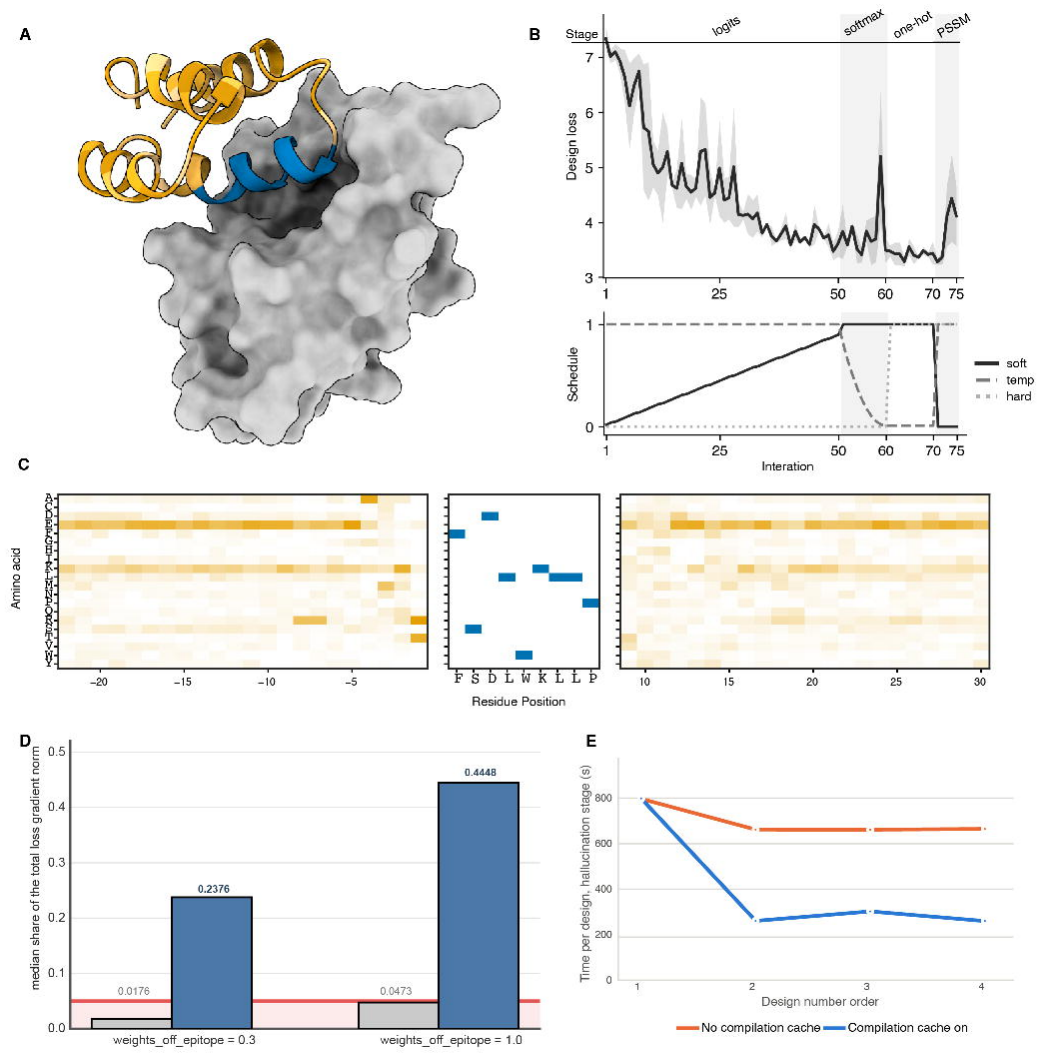
PartialCraft uses AF2 backpropagation with loss functions to guide trajectories towards hallucinated motif scaffolds. **(A)** A designed binder (orange) built around a fixed motif (blue) on the target surface (grey). **(B)** Design loss over the 75 iterations, median with interquartile range, above the schedule of each optimisation stage: logits, softmax, one-hot and PSSM semi greedy. Black line indicates the mean and grey indicates the min and max of 2 trajectories. **(C)** Position-specific scoring matrices either side of the fixed motif, with the fixed motif residues shown between them. Variation in yellow is proportional to probability and indicative of hallucination iterating through continuous representation of amino acid residues. The amino acids glutamate and lysine are overrepresented during hallucination with AF2 backpropagation. **(D)** Share of the loss gradient before (grey, BindCraft) and after (blue, PartialCraft) normalisation for off epitope contact. **(E)** Time per design as a function of position within a run for the hallucination stage only. The compilation cache removes recurrent JAX compilation from BindCraft runs (16 independent trajectories).

BindCraft calls AF2 inside its optimisation loop, and those calls dominate a large share of BindCraft’s total runtime, so even modest speed-ups to AF2 translate into meaningful gains overall. AF2 is implemented in the GPU programming tool Jax which compiles a separate executable per GPU type for each total complex length, which is the sum of the length (in amino acids) of the binder, and the target. To eliminate this repeated, redundant compilation, we enabled the persistent on-disk cache keyed by input shape (which is a function of input length) and GPU type, that can be shared by processes across machines. Caching reduced time per design at both the hallucination and prediction stages (**Figure 2E; Supplementary Figure 3A**). Hallucination fell from 676 to 274 s (59% faster) and AF2 prediction and scoring from 169 to 42 s (−127 s, 75% faster), reducing time per design from 895 to 364 s for an overall time saving of 59% (**Supplementary Figure 3A**).

### Partial design improves *in silico* success rates in a target dependent manner

Binder design can initialise from a random sequence or be seeded with a natural motif. To compare motif scaffolding, we compare PartialCraft against motif-scaffolding with BoltzGen and RFdiffusion3. To compare PartialCraft against *de novo* design, we used *de novo* BindCraft, and *de novo* RFdiffusion3 as another point of comparison. We selected five varying target–peptide pairs to specifically benchmark motif-scaffolding binder design which presented different challenges: MCL-1 with BIM BH3, BCL-2 with BAX BH3, KEAP1 with NRF2 ETGE, WDR5 with MLL1 Win, and PSD-95 with CRIPT (Doyle et al. 1996; Lo et al. 2006; Czabotar et al. 2007; Patel et al. 2008; Ku et al. 2011). We kept the inputs, hotspots, and sequence design identical between partial design runs. We also kept the *de novo* design parameters and used hotspots to direct binding towards the peptide interface. We produced 100 design runs per arm and then used ProteinMPNN to generate 8 designs for each backbone produced by every design method and prevented PartialCraft and BindCraft from discarding these designs so that we could fairly compare between design methods. We then used AF2 and Boltz-2 to predict the putative complexes and assessed filter passing and whether the motif had been retained in the new designs (**Figure 3**). To determine an accurate filter to assess new designs, initially we predicted the peptides first in complex with their natural cognate protein and then swapped with the other four targets we used and compared the predicted structures against the crystal structures (**Figure 3A**). While AF2 interface PAE (predicted aligned error) is commonly used as a filter, it failed to accurately predict the correct pose of the natural peptide in KEAP1 and WDR5 and was therefore not an effective filter to discriminate the natural interactions from non-interacting pairs (**Figure 3A**; AF2-ipAE AUC = 0.56). Of the metrics we analysed here, Boltz-2 pDockQ2 (AUC = 0.99) and Boltz-2 interface pde (AUC = 0.98; predicted distance error) separated the correct pairs from the incorrect pairs most often. For the new designs, Boltz-2 pDockQ2 often resulted in a bimodal distribution, indicating distinct separation between low scoring putative non binders and high scoring putative binders (**Figure 3B**). We observed substantial variation between targets and design algorithms for Boltz-2 pDockQ2 scores (**Figure 3B**). Consequently, to analyse the new designs, we used a combination of filters from the literature as well as adding the calibrated filters of pDockQ2 > 0.7 and interface PDE ≤ 1 Å (**Figure 3C**; **Supplementary Table 1**; (Pacesa et al. 2024; Overath et al. 2025)).

**Figure 3:**
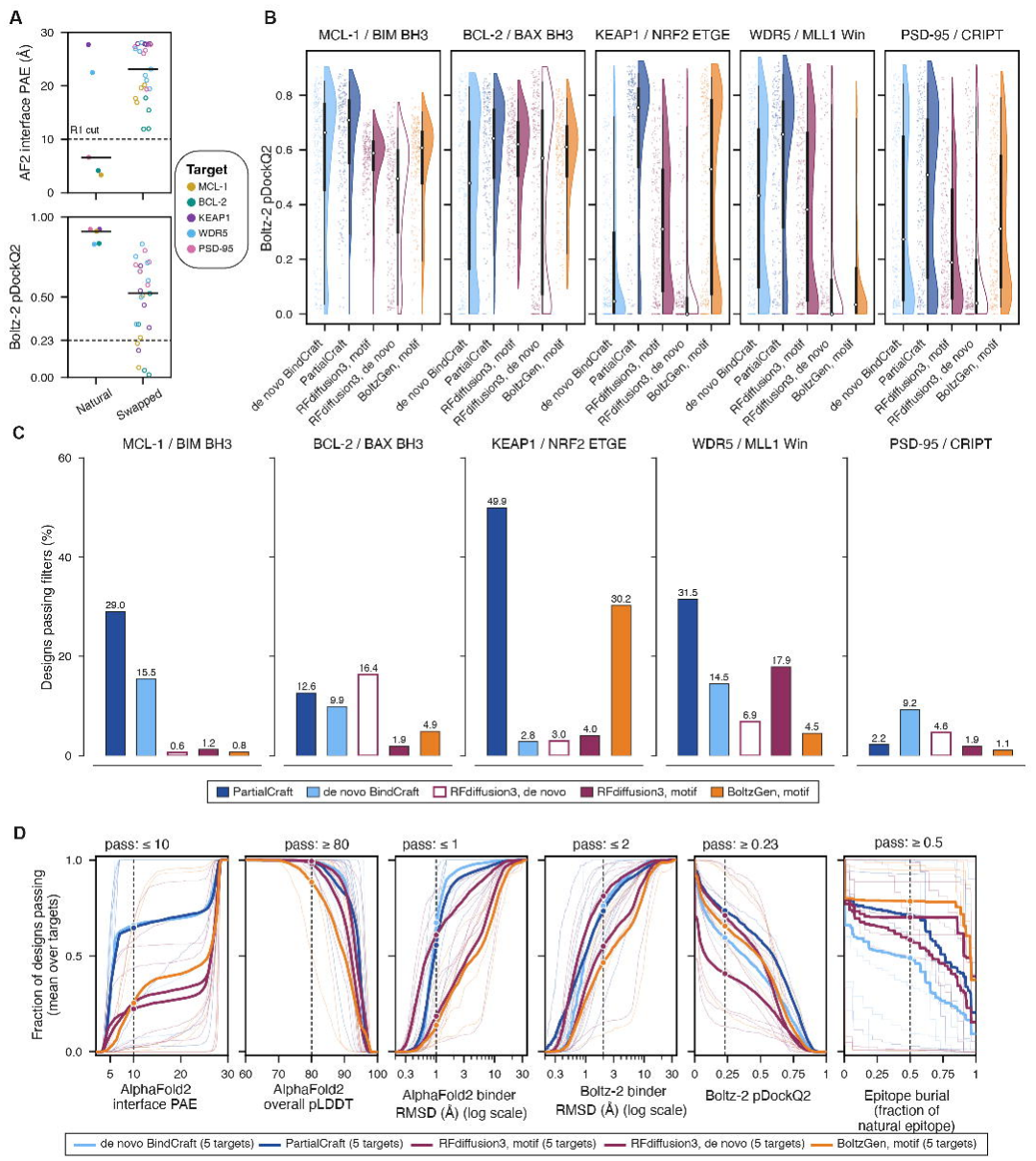
PartialCraft motif scaffolding from a peptide performs comparably or outperforms state of the art *de novo* design or diffusion-based motif scaffolding. (**A**) Scores from Boltz-2 predictions for the calibration of filter settings using natural peptide-protein pairs (Natural; full) and negative control (Swapped; hollow; n=34) with non-corresponding peptides against the other targets or randomly shuffled peptide sequences predicted against the targets. Colours indicate the target and hollow circles indicate where the target does not match the original peptide. (**B**) Distribution of Boltz-2 pDockQ2 scores for all designs for each algorithm against every target (n=100 designs, with 8 sequences sampled for each backbone for every design algorithm). Median indicated by circle, IQR indicated by thick black line and 5^th^-95^th^ percentile indicated by thin black line. (**C**) Percentage of designs passing the calibrated filter for these targets (AF2 pLDDT ≥ 90; Boltz-2 binder RMSD ≤ 3.5 Å; Boltz-2 pDockQ2 ≥ 0.7; Boltz-2 interface pde ≤ 1.0 Å). The number of designs including MPNN resampled designs passing is reported in Supplementary Figure 4**. (D)** Mean fraction of designs for all five targets passing commonly used filters from each design algorithm. Common thresholds are described above each figure and identified as a dotted vertical line. Scales for each metric (x-axis) change depending on metric between log and linear. Bold colour lines indicate the mean and smaller yellow lines indicate each target score. Epitope burial fraction is calculated using the AF2 predicted complex.

PartialCraft was the best performing algorithm within our filters against the targets MCL-1, KEAP1 and WDR5 (**Figure 3C**). Against BCL-2 PartialCraft was also one of the top performing algorithms, behind RFdiffusion3 *de novo*. Interestingly, all partial design algorithms performed worse against the PSD-95 target. This may be the result of a unique aspect of the peptide-protein interaction which requires the C-terminal of the peptide to be the end of the chain. Among the other design methods, BindCraft was consistently one of the highest performing algorithms, and was the best performing algorithm against PSD-95. We averaged the pass rate for metrics of interest across the five different targets, and this demonstrated the consistent performance across different metrics (**Figure 3D**). Taken together, these results demonstrate that PartialCraft performs comparably, or better than many state-of-the-art tools on four of the five targets we selected across both the metrics in our filter from orthogonal prediction, and many other AF2 metrics.

Next, to understand the diversity of the designs generated, we calculated the pairwise TM score between all designs (**Supplementary Figure 5A**). Among the partial design methods, PartialCraft often had the lowest median TM score, except for the WDR5 and PSD-95 targets where BoltzGen motif-scaffolding had a lower shared TM score (**Supplementary Figure 5B**). Next, we tested how many distinct folds each algorithm created, which may be critical to diversify options for a binder design campaign (**Supplementary Figure 5C**). Both PartialCraft and BindCraft produced more unique clusters of proteins in comparison to the diffusion models (**Supplementary Figure 5C**). These data are consistent with other findings assessing the structural variation of binders from BindCraft (Lin et al. 2026). To understand how many distinct folds were generated, we compared the pairwise TM score between all the designs from each program (**Supplementary Figure 5D**). On all targets, no two designs produced by BindCraft had a TMAlign score ≥ 0.9, and PartialCraft only had two designs which shared a similar fold in the WDR5 target (**Supplementary Figure 5D**). At a TMAlign ≥ 0.9, PartialCraft also exhibited much fewer designs with the same predicted fold than RFdiffusion3 *de novo* and motif-scaffolding, and BoltzGen motif scaffolding (**Supplementary Figure 5D**).

To understand the GPU time required for a design campaign, we compared the GPU seconds taken per design run between the different methods against the MCL-1 and BCL-2 targets (**Supplementary Figure 3**). As expected, PartialCraft in either *de novo* or motif scaffolding mode result in much greater GPU seconds per design run, compared to the diffusion methods although the compilation cache changes decreased subsequent runs where the shape is compiled (**Supplementary Figure 3B-C**). Increasingly, methods look to re-predict generated binders with orthogonal tools (e.g. AF2, Boltz) in an effort to reduce the available set of binders for *in vitro* characterisation (Xi et al. 2026; Zhu et al. 2026). While diffusion methods are much faster in comparison to hallucination, re-prediction took the bulk of the time for a design campaign (**Supplementary Figure 3D**). Finally, we compared the time taken for each algorithm per filter passing design, and found in most cases the hallucination models performed comparably or better (**Supplementary Figure 3E**). Indeed, the total GPU seconds per design passing filters for BoltzGen and RFdiffusion3 motif scaffolding was 3-4x that for PartialCraft when designing binders for BCL-2. For the other targets, GPU seconds per filter passing design were all comparable and the fastest time for MCL-1 was using diffusion methods (**Supplementary Figure 3E**).

During a design run, PartialCraft (and BindCraft) will reject trajectories if they do not pass initial filter gates (Pacesa et al. 2025). Consequently, during *de novo* design generation BindCraft generated between 1.6 and 6.43 times as many attempts compared to the diffusion methods which do not discard designs initially (**Supplementary Figure 4**). PartialCraft performing motif scaffolding only took 1.25 to 2.02 trajectories for a passable design indicating most trajectories end up with an accepted design (**Supplementary Figure 4**). While PartialCraft discards some of the MPNN designs, this did not reduce the number of designs which passed the filters (**Supplementary Figure 4**). Collectively, these results demonstrate that motif scaffolding using PartialCraft performs comparably or substantially better when assessing filter passing designs depending on the target with comparable GPU time per design.

### Initialising binder hallucination with a diffusion generated backbone can improve accepted designs per GPU-hour

In hallucination protocols like BindCraft, trajectory generation is initialised as a random sequence, and thus early iterations are dominated by the minimisation of loss from a disordered prediction to a confidently folded one. As diffusion models offer substantially lower computational cost with fast production of folded designs, we modified BindCraft to allow a trajectory to be initialised (seeded) from an existing diffused sequence, and to run a shortened schedule in place of the default. We then benchmarked PartialCraft’s performance against default random initialisation for the common protein design targets PD-L1, IFNAR2 and IL-7Rα. We selected these targets as they have demonstrated successes with both diffusion methods and hallucination models, as we wanted to avoid confounding our results with more difficult targets (Watson et al. 2023; Pacesa et al. 2025). We sampled initial seed sequences randomly from a pool of 832 putative designs from RFdiffusion for each target. We then assessed the success of designs based on whether the designs passed an AF2 Initial-Guess Filter (AF2-IG confidence measures established by Watson et al (Watson et al. 2023) or BindCraft’s filters (**Supplementary Table 2**; **Supplementary Table 3**). We also used Boltz-2 as an orthogonal design evaluation tool and specified a Boltz-2 design filter from the literature (**Supplementary Table 4; Zhu et al. 2023)**.

Seeding increased the number of accepted designs per GPU-hour within a 95% confidence interval (**Figure 4A**). For PD-L1 and IFNAR2 seeding reduced GPU time per accepted design relative to BindCraft. Part of the reduction in GPU time is attributable to the reduced trajectory schedule instead of the seed. We did not observe a trend between the filters used and the impact of seeding on GPU hours. Overall, both the proportion of seeded and unseeded designs accepted by the Boltz-2 filter did not differ substantially for these three targets (79% and 71% respectively). Interestingly, the AF2-IG filter accepted seeded designs at a higher proportion, and conversely the BindCraft filters preferentially accepted unseeded designs (**Figure 4B**). Both seeded and unseeded designs were not substantially different across a range of AF2 design metrics (**Figure 4C**). Median shape complementarity exceeds 0.6 for both seeded and unseeded designs on all three targets, and median interface confidence (ipTM) exceeds 0.5 for PD-L1 and IL-7Rα. However, when seeding PartialCraft with RFdiffusion backbones, the accepted seeded designs rarely differ in fold from the supplied seed (**Supplementary Figure 6**). While seeding can reduce computational cost, we observed an increase in the TM score for seeded designs in comparison to unseeded designs (**Supplementary Figure 6**).

**Figure 4:**
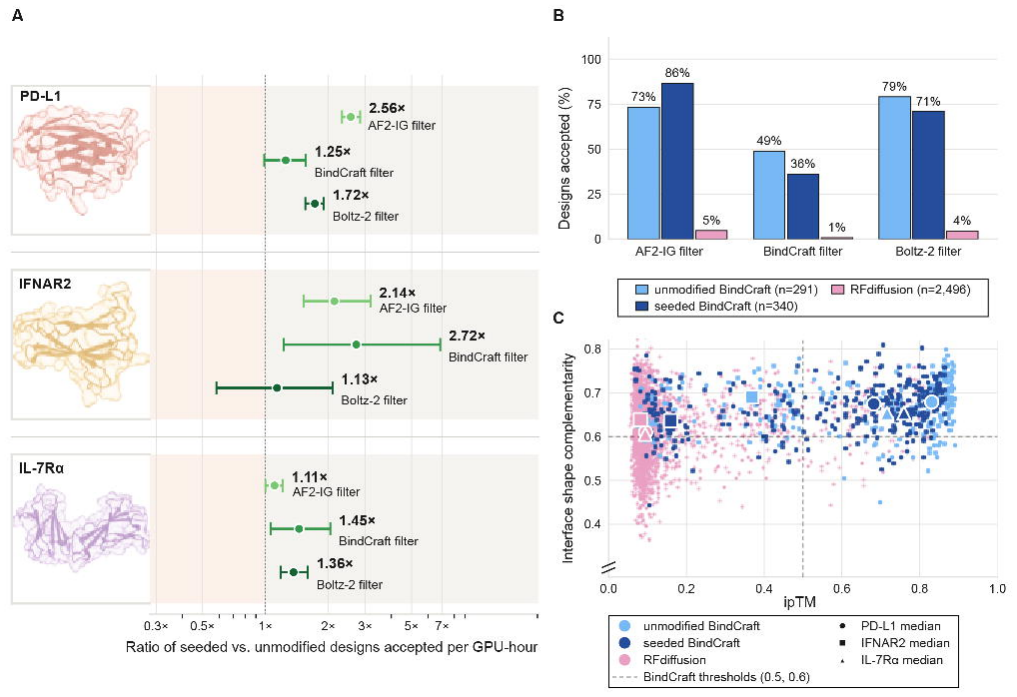
Seeding improvement of BindCraft depends on target and acceptance filter. **(A)** Ratio of accepted designs per GPU-hour for seeded BindCraft against unmodified, under each acceptance filter. Bars represent the 95% confidence interval. Intervals are 95% ranges from 10,000 binomial resamples of each arm’s design pool, and an arrowhead marks a bound lying beyond the plotted range. A fixed number of designs were generated and the filter accepted some of them. The bar represents the range the ratio covers when which designs pass is redrawn by chance at the observed pass rate. A speedup ratio is undefined where the unmodified arm accepted no designs (PD-L1: 211 unmodified, 211 seeded; IFNAR2: 45 unseeded, 88 seeded; IL-7Rα: 113 unseeded, 91 seeded designs). **(B)** Proportion of designs passing each filter for each design method. Percentages give the fraction of designs each filter accepted. **(C)** Interface confidence (ipTM) against average interface shape complementarity for all designs in experiment. Dashed lines mark BindCraft’s passing design threshold of ipTM ≥ 0.5 and shape complementarity ≥ 0.6 (n=3127 designs).

### Bias during MPNN decode stage can nudge designs towards improved biochemical properties

The eventual experimental success of a *de novo* protein binder is largely dependent on *in vivo* stability, low immunogenicity, and tolerance of different environments. Consequently, success may be contingent on the hydrophobic surface a putative binder exposes, or whether its sequence contains residues that oxidise or deamidate. BindCraft and others demonstrated substantial success by including MPNNsol to enhance solubility of designs following observations of poor expression of *de novo* designs (Pacesa et al. 2025; Silke et al. 2026). Building on this, we wanted to explore if it was possible to optimise for additional metrics either in the hallucination stage or the ProteinMPNN sequence stage. Indeed, a recent reanalysis of the Adaptyv EGFR competition suggests that low predicted aggregation propensity was the most robust signal for binder design success (Cotet et al. 2025). Therefore, we began defining loss terms for spatial aggregation propensity (SAP) and surface hydrophobicity. Any changes made to the backbone were overwritten during the ProteinMPNN stage (**Supplementary Figure 7**). As ProteinMPNN can redesign all residues outside the interface, we next biased the ProteinMPNN decoding process itself (**Supplementary Figure 8**).

ProteinMPNN emits a probability distribution over the twenty amino acids at each position and samples from it and so a term added to those logits before sampling steers amino acid composition directly. As the bias is added to ProteinMPNN’s logits, the existing controls for omitted amino acids and fixed positions still apply, and the bias only shifts the choice among the residues they allow. We found that we could bias away from: apolar and aromatic residues exposed on the non-interface surface, exposed methionine and tryptophan, residues completing a deamidation, isomerisation or glycosylation motif, net charge at pH 7.4 within the range −6 to −2 e, and ESM-2 scored more natural sequences. We evaluated each bias term alone and also searched bias combinations and varying weights (**Figure 5**; **Supplementary Table 17**; **Supplementary Table 18**; **Supplementary Table 19**). We hallucinated 397 backbones against PD-L1 (143), IL-7Rα (134) and IFNAR2 (120) with filtering disabled. Each combination sampled eight sequences per backbone, and selected the one with the best ProteinMPNN scoring, a total pool of 3,573 putative sequences. To understand the impact of the ProteinMPNN bias, we compared these designs against sequences produced by ProteinMPNN’s default configuration.

**Figure 5:**
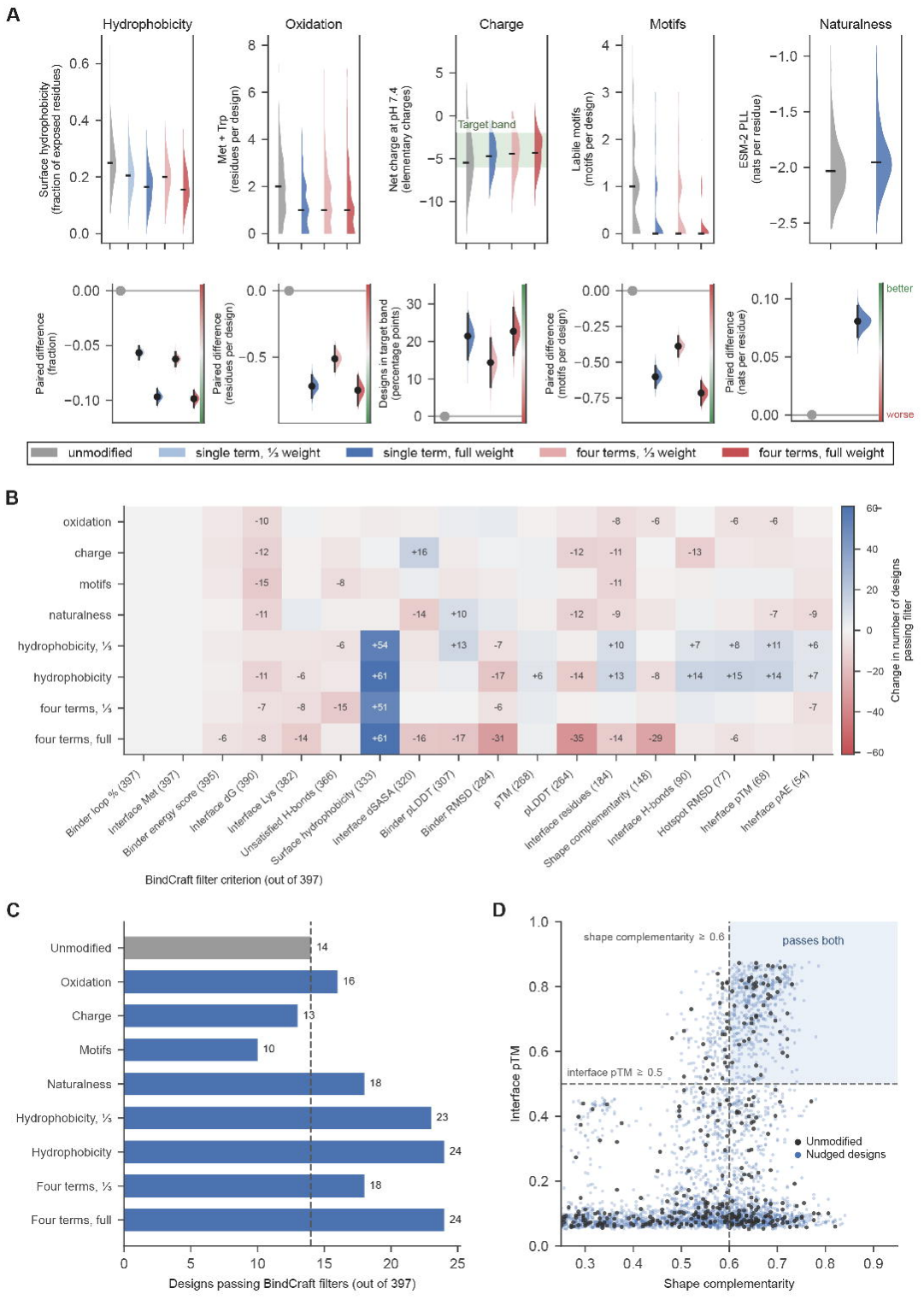
ProteinMPNN logit bias nudges designed binder towards different qualities. **(A)** Each bias term measured for its impact on design. *Surface hydrophobicity* is the fraction of exposed binder residues that are apolar or aromatic. *Oxidation* counts the number of oxidation-prone amino acids (methionine and tryptophan). *Charge* is net charge at pH 7.4, computed with Biopython on the Bjellqvist pKa set (Bjellqvist et al. 1994; Cock et al. 2009). Solubility is lowest where pH equals pI, so the shaded band shows the pI range that is clear of the formulation pH. *Motifs* is the count of chemically labile sites: asparagine deamidation, aspartate isomerisation, and N-glycosylation sequons. *Naturalness* is the ESM-2 pseudo-log-likelihood per residue (PLL) and is higher when a sequence is more similar to natural sequences (Lin et al. 2023). Columns are estimation plots, which report the size of the effect and its uncertainty. The upper section is the property distribution per configuration and the lower row the bootstrap distribution of the paired within-backbone difference from the unmodified control (10,000 resamples) with its 95% percentile interval (397 backbones, 3,573 delivered designs)**. (B)** Paired change in the number of designs passing each of BindCraft’s 18 filter criteria per bias term. **(C)** The number of designs passing all 18 criteria across each bias type. **(D)** Interface pTM against interface shape complementarity. Dashed lines indicate BindCraft’s minimum passing thresholds (3,573 designs).

Every adopted bias term directed the binder towards the intended property (Figure 5**A**). Interestingly, the impact of a single term was not reduced when combined with the other three terms, meaning the optimisation of multiple properties was possible. Moreover, each design term impacted the number of designs passing each of BindCraft’s individual filters distinctly (**Figure 5B**). Unsurprisingly, weighting surface hydrophobicity increased the number of designs passing BindCraft’s surface hydrophobicity filter at the greatest magnitude (**Figure 5B**). On their own, weighting motifs and charge reduced the number of final designs accepted by filters in comparison to the unweighted ProteinMPNN (**Figure 5C**). However, all the other terms and the combination of hydrophobicity, oxidation, charge and motif weighting increased filter passing (**Figure 5C**). The improvement to the BindCraft pass rate for the biased conditions against the default were not statistically significant due to the small number of total designs. Finally, the impact of these nudges, did not impact the final AF2 ipTM or shape complementarity in comparison to the backbones with the supplied ProteinMPNN (**Figure 5D; Supplementary Table 20; Supplementary Table 21**). Finally, we tested whether bias of both sequence and structure would improve designs, but we observed the bias to the sequence had a greater impact and the structure based bias reduced filter passing designs (**Supplementary Figure 9**; **Supplementary Table 15**; **Supplementary Table 22**).

### Stochastic *in silico* filters predict *in vitro* success better in combination

To understand the behaviour of filters on alignment with *in vitro* binding we investigated the filter-passing convergence and alignment with *in vitro* binding of 3,760 experimentally characterised designs from Overath *et al* (Overath et al. 2025). Many binder design tools use a combination of metrics to filter designs, and so we looked to compare filter sets to assess prediction of *in vitro* binding on this dataset rather than looking for a single metric that can predict binding (Overath et al. 2025). When benchmarking, we observed differential discrimination between filters from AF2 and Boltz-2 and we established a more appropriate filter for the design case we were testing. Building on this filter, we constructed a PartialCraft filter, which combined terms from AF2 and Boltz-2 to test if this would improve distinction between binders and non-binders in this dataset (**Supplementary Table 12**). Single published filters failed to discriminate validated binders at an acceptable rate (**Figure 6A**). Interestingly, the combination of filters did not uniformly increase precision or sensitivity (**Figure 6B**). While the combination of the PartialCraft filter and BindCraft filter increased precision, sensitivity was decreased as a substantial number of all designs were excluded. Conversely, the combination of the BindCraft and Boltz-2 filter decreased precision (**Figure 6B**). However, the sensitivity of the Boltz-2 filter was improved by combination with the other two filters. The combination of all four filters (the AF2-IG, BindCraft, Boltz-2 and PartialCraft) was less precise than all filters alone (**Figure 6B)**. No combination was both precise and sensitive. Motivated by the low precision for all the filters, we looked to see if another combination of AF2 and Boltz-2 metrics could be applied to increase precision on this dataset, and constructed filters which were sensitivity or precision focused (**Supplementary Figure 10A**). To establish these filters and ensure these filters were not overfit, we constructed the filters on fourteen of the fifteen targets and then tested the filter on the final target. The constructed precision and sensitivity focused filters both improve precision and sensitivity respectively in this dataset (**Supplementary Figure 10B; Supplementary Table 5; Supplementary Table 6; Supplementary Table 11**).

**Figure 6:**
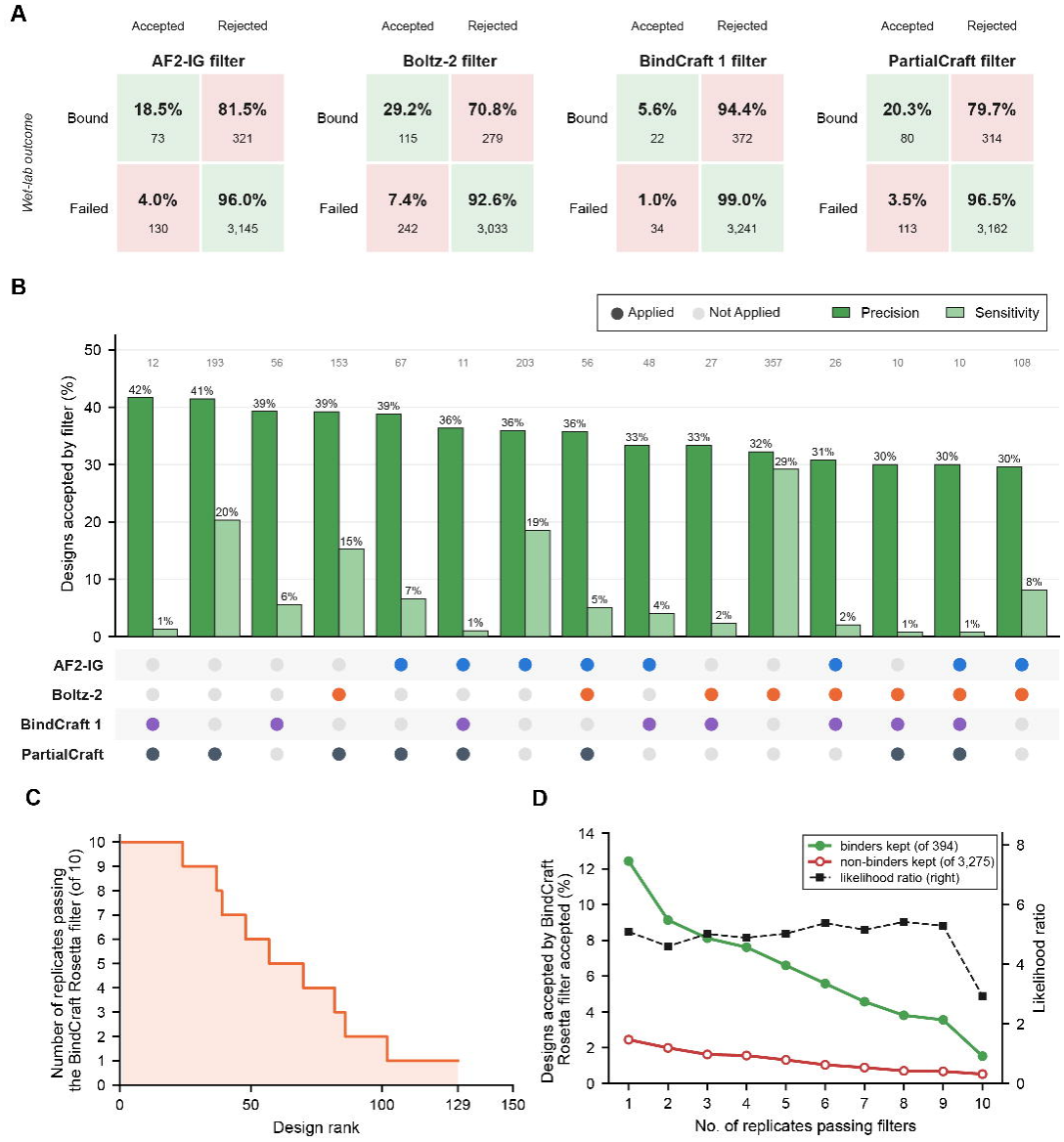
Acceptance filters are stochastic and merging different filters may improve prediction of in vitro success, but no combination is both precise and sensitive. **(A)** Success rates for the filters from different design algorithms applied to the Overath *et al*. binder set. PartialCraft filter contains values from Boltz-2 and AF2. **(B)** Binder success in vitro for filter agreement, shown as decision rules ranked separately by precision (left) and by sensitivity (right). Rules are nested and the intersection of the rules is taken. Each *n* refers to the number of designs accepted by the rule intersection. A stricter rule can have a smaller *n* at higher precision. **(C)** Convergence of filter passing between ten independent single relaxation runs (3,669 designs). **(D)** Percentage of designs accepted between wet lab binders and wet lab non-binders (left-y-axis) and Likelihood ratio of filter-passing designs also aligning with wet-lab validation (right y-axis).

As we observed a large difference between filters providing sensitivity and precision, as well as target specific impacts of metrics, we reasoned that during binder design, in certain cases different filters may want to specifically select for different things. Additionally, binder design by hallucination is reported to have higher success with hydrophobic interfaces (Pacesa et al. 2025). Therefore, we also defined two additional filters using AF2 and Boltz-2 for hydrophobic and polar interfaces that could be used based upon the predicted content of the interface in an effort to select more specifically for behaviour (**Supplementary Figure 10C; Supplementary Table 7; Supplementary Table 8; Supplementary Table 9; Supplementary Table 10**). We assessed these filters on this dataset on their precision and sensitivity in binder-target complexes with interfaces we determined were hydrophobic or polar against the BindCraft filter (**Supplementary Figure 10D**). The hydrophobic interface filter narrowly increased the precision and sensitivity in comparison to the BindCraft filter. In contrast, the defined polar interface filter was more sensitive for putative polar or charged interface predicted complexes, but not more precise. As these filters also excluded a large set of the overall binders, the distinction between these filters after bootstrapping was not substantial (**Supplementary Figure 10D**). As interface composition may be target specific and binder design success is conditional on targets, next we wanted to assess target specific behaviour of filters. For each filter we tested, we calculated the acceptance rate for all designs and showed that in most cases filters did pass include a single design against some targets (**Supplementary Figure 10E**). Taken together, our data shows that filters for interface types generally fail to effectively distinguish binders and non-binders on this dataset with greater precision than general filters.

The final step in the PartialCraft and BindCraft campaign is relaxation using PyRosetta FastRelax and scoring on filtering on this. Therefore, we then interrogated the role of PyRosetta FastRelax filters on prediction of *in vitro* success. Interestingly, we observed substantial variance between different independent relaxations and filter passing (**Figure 6C**). Indeed, multiple independent runs of FastRelax passing filters did not detectably improve prediction of wet-lab binding success except when considering the union of 10 independent runs (**Figure 6D**). Accepting a design that passes in any of ten replicates roughly doubled the true binders accepted (McNemar, p < 1.5 * 10^-8^). Therefore, in PartialCraft, we have linked the final predictive stage with ProteinDJ to allow effective re-prediction with Boltz-2 to apply additional computational filters. We have also added settings to the PartialCraft code to allow optional additional FastRelax stages and to accept designs which meet the union or intersection between runs.

## Discussion

We have developed a modular architecture extending BindCraft to allow for the partial hallucination around a known scaffold, partial hallucination of a binder or diffusion designed binder. To enable this, we rebuilt the BindCraft pipeline into separate, typed components which also allowed modular replacement of different loss functions, and changes to other components in the design pipeline. These changes enabled not only motif-scaffolding and partial hallucination of known complexes, but seeding designs from diffusion models, and changes to the application of filters from our findings about the stochasticity of them. We were also able to implement changes to reduce the computational time of BindCraft. PartialCraft can be used for the specific case we describe here, performing motif-scaffolding and interface redesign, but it can still be used for *de novo* design. Our changes also will allow rapid incorporation of other innovations within the protein design field. On the targets we selected and within computational filters, we show that PartialCraft performs comparably or better than state-of-the-art tools and produces unique protein folds. As our results suggest that successful *de novo* protein design is highly target dependent, utilisation of multiple tools, and the ability to move between diffusion and hallucination models, is critical for future application to novel protein targets. We also do not claim PartialCraft to be a one size fits all approach. Our results demonstrate substantial target variability and filter stochasticity, and we encourage users to consider target specifics and filter stochasticity to ensure success of design campaigns. Indeed, the modular architecture of PartialCraft should be leveraged to facilitate specific changes for target specific requirements.

To improve the success of protein design, we and others have looked towards using more stringent *in silico* filters (Cotet et al. 2025; Overath et al. 2025; Pacesa et al. 2025). Identification of a highly predictive *in silico* filter of binding would increase success of protein design campaigns across a range of targets, because labs would be able to better select designs for wet lab testing. Additionally, more accurate *in silico* filters would support the development of design methods as filter metrics are regularly used as the optimisation objective for binder design tools. A meta-analysis of published binders suggested that AF3 ipSAE was the best predictor of binding across a set of *de novo* binders (Overath et al. 2025). However, while we reasoned that using a filter which empirically suggested higher alignment with binding to steer designs would lead to better designs, we observed no greater success when using ipSAE or actifpTM as a loss function in passing the overall filters. This may be because ipSAE and actifpTM are only weakly correlated with BindCraft’s handcrafted filters. Although AF3 ipSAE is the most predictive metric identified to date, its median precision at the max F1 threshold is just 0.54, so nearly half of its predicted binders are false positives (Overath et al. 2025). Therefore, no computational metric has yet been discovered that reliably predicts binding, so steering design through a loss function risks optimising filter passing rather than binding. Including ipSAE in the loss did not improve filter passing, and its effect on *in vitro* binding remains unclear. Identifying differentiable computational metrics that can be used as optimisable functions to steer putative designs towards experimental binding is a critical unsolved problem in *de novo* protein design.

In our reanalysis of the Overath *et al* binder design dataset focused on different tool filters, we demonstrated that BindCraft’s filter relying on PyRosetta is stochastic. Additionally, we revealed that no published filter effectively distinguished between binders and non-binders. Interestingly, using the intersection of multiple filters often damaged the precision of filters alone. Our results suggest that the combination of the BindCraft filter and the PartialCraft combined filter we defined would be the most precise method, and other filters exclude more true positives than false positives. However, these findings are constrained to a small dataset of *de novo* binders without strong agreement for a term which discriminates binders from non-binders. Importantly, these results are also on a small subset of the total experimentally validated binders, and therefore we cannot accurately extrapolate to all filters for all targets. In addition, this dataset is substantially asymmetrical and has 7.6 x more non-binders than binders. Our results further suggest that performing multiple relaxes, or seeds for a prediction may provide a way to improve confidence in the filter. This stochasticity of filters we observed suggests utilising multiple orthogonal filters may be preferential, to look for across seed and across tool agreement. Alternatively, it may be better to look towards training a classifier which can be used within a design campaign as a selectivity tool which can capture and tolerate some of the stochasticity of the single metrics (Schmid and Walter 2025; Mischley et al. 2026). Indeed, AlphaProteo describes this as part of the pipeline, but no public design pipeline leverages this method yet (Zambaldi et al. 2024). Our work benchmarking PartialCraft promotes the use of hallucination methods which generate fewer, but higher confidence passing designs per GPU hours. Diffusion models generate far more designs per GPU hour, but this advantage in speed is offset by the substantial increase in GPU cost of evaluation with orthogonal tools.

We showed that optimisation of biochemical and biophysical qualities such as apolar and aromatic residues exposed on the non-interface surface, exposed methionine and tryptophan, residues completing a deamidation, isomerisation or glycosylation motif, net charge at pH 7.4 within the range −6 to −2 e, and ESM-2 scored more natural sequences could be performed by modifying ProteinMPNN. Therefore, we found that biasing the decode step instead places the objective at the last stage that determines composition, and because the term is added to the logits it inherits ProteinMPNN’s existing omission and fixed-position controls and requires no retraining, unlike MPNNsol, which required the network to be retrained. Each term also positively shifted its objective with minimal or no cost to the BindCraft filters. Only the full combination of objectives resulted in a measurable penalty on pLDDT and binder RMSD. We interpret this as competition for a conflicting and finite set of non-interface positions, rather than a general incompatibility between developability and confident folding. Surprisingly, the surface hydrophobicity term and the full combination (hydrophobicity, oxidation, charge and labile motifs) both increased the number of designs clearing the default BindCraft filters. This finding is consistent with the reanalysis of the Adaptyv EGFR competition in which low predicted aggregation propensity was the most robust correlate of success (Cotet et al. 2025). A substantial limitation is that every developability objective we biased towards is a computational proxy for protein developability, lacking wet lab validation. Similarly, our work demonstrating the absence of an impact between ipTM, ipSAE and actifPTM loss functions lacks wet lab validation and may have an impact here, that we could not observe. Furthermore, as acceptance filters themselves discriminate binding and non-binding in putative binders poorly, we also cannot conclude these changes do not have a cost to experimental binding and affinity *in vitro*. We have released this ProteinMPNN redesign as NudgeMPNN, so this can be used independently of PartialCraft in any protein design pipeline.

During preparation of this manuscript, the code for BindCraft2 was released by the original authors of BindCraft (PacesaLab 2026). Our work distinctly allows motif scaffolding around a fixed backbone in complex with a target, maintaining a pose or orientation. This allows the redesign of biological interfaces as a starting point, to engineer known interactions or protein-protein binding dependent regulation. This is a critical aspect of binder design and extends the hallucination method to have the capacity to perform this function. BindCraft2 implements held scaffolds (such as nanobodies (VHH) or scFv), however does not allow initialisation from a pose. BindCraft2 similarly adds a coldspot term and provides a similar refactor to a typed, layered configuration interface for ease of future development. We believe PartialCraft provides a tool for a distinct yet important use case for protein design – redesign of existing biological interactions. BindCraft2 implemented new filters, and for completeness we extended the reanalysis of the Overath *et al* binder dataset with the new BindCraft2 filters (**Supplementary Figure 11**). The combination of BindCraft and BindCraft2 filters improved precision, but no filter was more sensitive with the addition of BindCraft2 filters. As BindCraft2 does not use PyRosetta, the improvement in precision seen in the intersection between BindCraft and BindCraft2 filters suggests the importance of using PyRosetta as an additional, orthogonal filter.

Genie 3 and RFD4-Proteina represent the next frontier for all-atom diffusion models and have demonstrated substantial success across a range of new targets (Corley et al. 2026; Lin et al. 2026). However, despite the broad advances in the field, AF2 backpropagation remains highly competitive (Stark et al. 2025; Lin et al. 2026). Additionally, different underlying ML architectures have been demonstrated to result in alternative protein classes, or complementary solutions to the problem of binder design (Lin et al. 2026). Potentially, utilising seeding from a diffusion model to a hallucination method may provide a way to expand variance of designs, and decrease design generation time. While slower and more GPU intensive, BindCraft achieves competitive results for per filter passing design. Moreover, as we and others have shown, designs from PartialCraft and BindCraft demonstrate diverse designs spanning different protein classes, and represent a complementary solution to protein binder design (Lin et al. 2026). Interestingly, the designs from RFdiffusion3, and BoltzGen were very similar and even had multiple designs with a highly similar structure within a batch of only 100 designs. While the gap between hallucination and alternative generative methods still exists, our work represents a necessary advance, synthesising state-of-the-art binder design to allow motif scaffolding and redesign of biological interfaces.

## Methods

### Implementation of PartialCraft

BindCraft designs binders by hallucination and passes sequences to AF2-multimer to predict the target-binder complex, and a loss on that prediction scores binder confidence and contact with the target. The gradient from this loss function is then used to update the sequence through each iteration. The designed binder sequence is initially represented as a continuous matrix with one row per position and one column for each of the 20 amino acids, so that it can be optimised by gradient descent. Each position starts as one weight per amino acid and must end the hallucination process as a single amino acid identity. AF2 is first given those weights directly rather than a distribution over them, so an amino acid position identity moves continuously, allowing more fluid exploration in solution than the rigid steps of single point amino acid mutations. As the hallucination progresses, the temperature is lowered to concentrate each position onto one or two residues. The last stage passes one amino acid per position with the gradient still running through the underlying softmax function.

To implement partial hallucination, we modified BindCraft so that a trajectory begins from a structure of the target and a specified chain, which can be a binder or even a motif that would not fold alone. Users then specify a residue range to preserve. Fixed positions are excluded from sequence optimisation. At fixed positions, the sequence weights are reset to a one-hot encoding of the input residue on every forward pass, so no optimisation stage can change them. This also prevents the mutation stage (later in the design process) from resampling these fixed positions.

Additionally, the geometry of the fixed chain is preserved in two ways. Its input coordinates are supplied to AF2 as a template, and a distogram restraint is added to the loss. For each residue pair, the distogram head predicts a probability distribution over a set of binned Cβ distances. We calculate the distogram restraint loss as the cross-entropy between this distribution and the bin that the pair occupies in the input structure, computed only over pairs in which both residues have input coordinates. All other amino acid positions are unrestrained.

During hallucination, AF2 receives the binder-target complex as arrays with one entry per residue. Each entry holds the residue’s amino acid, its atom coordinates and a mask showing which atoms have coordinates. If the putative binder’s length does not change, these entries can be passed directly as a contiguous list. However, if the length changes, the number of entries no longer matches the input shape, so we rebuild from a “partial hallucination” specification. This specification includes an ordering of segments within the binder, as well as the number of residues between consecutive segments. We calculate the total binder length from this custom specification, which enables partial redesign to grow or shrink the putative binder.

Finally, ProteinMPNN redesigns the sequences of the trajectories that pass BindCraft’s filters. As in the original BindCraft, the target chain and, optionally, the interface are held fixed during amino acid sampling. We simply extend this list to optionally include every motif position, to also hold these additional residues fixed.

### Caching AF2 reduces the GPU time per design

AF2 is implemented in JAX, which compiles each function to a GPU executable keyed on the shapes of its inputs. By default, BindCraft constructs a fresh ColabDesign model for every trajectory, so the same executables are compiled again for each design. We enabled JAX’s persistent on-disk compilation cache, which writes each executable to a directory and loads it instead of compiling. All measurements used one NVIDIA A100. This experiment was run in an unmodified BindCraft image under Python 3.10.19 and JAX 0.6.2, against PD-L1. As BindCraft reports a single time per design, and that time includes both compilation and the hallucination process itself, we measured compilation in two ways. First, we timed building an AF2 model and ran one prediction three times to reduce the impact of variances between trajectory generation. We ran it under three cache conditions:

i. no cache, where the model must be compiled from scratch each time;
ii. an empty cache directory, so JAX compiles and writes the result to disk;
iii. a populated JAX cache directory, so the compiled result is loaded from disk

Next, to time each stage independently and exclude the timing cost of fixed stages such as PyRosetta, we added a custom phase timer to BindCraft, which was implemented as a Python context manager wrapping each design stage.

### Benchmarking PartialCraft

We used five target-peptide complexes from the PDB: MCL-1 with BIM BH3, BCL-2 with BAX BH3, KEAP1 with NRF2 ETGE, WDR5 with MLL1 Win, and PSD-95 with CRIPT (Doyle et al. 1996; Lo et al. 2006; Czabotar et al. 2007; Patel et al. 2008; Ku et al. 2011). Motif windows were chosen by per-residue buried surface area in the native complex to ensure similar residue burial area. The target and donor chains were renumbered contiguously so that all generators used identical coordinates. To determine an effective computational method to discriminate binders and non-binders, we predicted the natural peptide and protein, and then swapped peptides against other targets, and randomly shuffled peptides and predicted them against the original five targets.

We used four programs to benchmark: PartialCraft, *de novo* BindCraft, RFdiffusion3 motif and *de novo*, and BoltzGen motif scaffolding. Each attempted 100 design runs. BindCraft and PartialCraft abandon trajectories they score as low-confidence or clashing and start another, so we prevented discarding of designs once the backbone was generated to ensure fairer comparison. The diffusion models have no abort stage and sample once per backbone. For consistency, for every backbone we used ProteinMPNN to redesign eight sequences and retained all of them. Designs were scored through ProteinDJ using AF2 initial-guess and Boltz-2 (Mirdita et al. 2022; Passaro et al. 2025; Silke et al. 2026). We filtered on AF2 pLDDT ≥ 90; Boltz-2 binder RMSD ≤ 3.5 Å; Boltz-2 pDockQ2 ≥ 0.7; Boltz-2 interface pde ≤ 1.0 Å. AF2 predictions used two models, and Boltz-2 a single replicate per design.

### Seeding a trajectory with a diffusion design

To determine whether seeding BindCraft with a putative binder from RFdiffusion could make it faster or produce better designs, we ran RFdiffusion at default settings on three targets: PD-L1, IFNAR2 and IL-7Ra. Seeds were drawn separately for each target by uniform random sampling from a delivered pool of 832 designs per target. Our control was BindCraft at default settings on the same three targets, with a schedule of 140 iterations. The seeded variant started from a randomly sampled RFdiffusion sequence and used a shortened schedule of 95 iterations. All variants were run through the ProteinDJ Nextflow pipeline (Silke et al. 2026). Compute cost is reported in GPU-hours, summed from the per-design execution times. ProteinMPNN was excluded because it runs on CPU and contributes minimally to total design duration. Trajectories ran on either an A30 or an A100-PCIE-40GB GPU. Across 564 and 228 trajectories on A30 and A100 GPUs respectively, a trajectory took 1.25 times as long on an A30 GPU as on an A100. We therefore applied a normalisation factor to eliminate GPU model variance, expressing all GPU-hours in A100-equivalent units.

### Bias during MPNN decode stage can push designs towards biochemical properties

We added a bias vector to the ProteinMPNN logits before sampling. ProteinMPNN outputs log-probabilities over the 20 amino acids at each binder position and samples residues autoregressively. A negative bias entry lowers the sampling probability of that residue (**Supplementary Figure 8**). We have implemented each term as a Python class defined by a target property, a weight in logit units, a residue mask and a mode. We have implemented the following modes to facilitate implementation of a diverse range of objectives:

a. Penalise mode adds a fixed, precomputed penalty to chosen residues at chosen positions before decoding begins. For example, the surface hydrophobicity term used it to penalise the selection of hydrophobic residues not at the interface.
b. Band mode recomputes the bias at every decoding step to keep a running property of the partial sequence inside a target interval. As an example, the charge term used it on non-interface residues to hold a running net charge, summed over side chains alone with the terminal groups excluded, between −6.0 and −2.0 e at pH 7.4.
c. Profile mode adds a precomputed per-position matrix, weighted and applied at every position. One use is the naturalness term, which added an ESM-2 profile to influence selection towards more natural amino acids without completely overriding ProteinMPNN.

We tested five different terms whose full implementation and configuration is defined in **Supplementary Table 14**. The control used default settings for ColabDesign and ProteinMPNN with no term. Backbones were hallucinated against three targets (**Supplementary Table 16**) with filtering disabled, accepting any trajectory except those clashing or low confidence. Sequences were decoded with soluble ProteinMPNN weights (v_48_020) at temperature 0.1 with cysteine excluded. Eight sequences per backbone were generated and the one with the best ProteinMPNN score was sampled. Each property was calculated for every design as defined in **Supplementary Table 18**. Each delivered sequence was re-predicted and filtered per prediction model, reproducing BindCraft’s validation. All comparisons were paired within backbone against the control. Differences are reported as the mean within-backbone difference with a 95% percentile bootstrap interval (10,000 resamples of backbones). Acceptance criteria were compared with McNemar’s test on paired outcomes, with Bonferroni correction for the 18 criteria. The sequence bias is the same ProteinMPNN surface hydrophobicity bias described in **Supplementary Table 17**. The structural loss is a new term that we added to the hallucination loss that penalises exposed hydrophobic surface mass. We calculated spatial aggregation propensity (SAP) per residue within a 5 Å side-chain neighbourhood and summed the positive values to give total SAP per design (Chennamsetty et al. 2009). We hallucinated two trajectory sets against three targets (**Supplementary Table 16**). Both sets used the same trajectory seeds and binder lengths. We then decoded each accepted backbone twice with ProteinMPNN, once with the sequence bias and once without.

Spatial aggregation propensity is a measure of how likely binders are to self-aggregate. It is a combination measure of side-chain solvent accessibility multiplied by the hydrophobicity of each residue, so it emerged as a natural starting point to explore if dual structure-sequence biases would result in better performance than sequence-only biases, as a result of being able to explore a larger and more flexible potential solution space than more limited sequence-only design space explored by ProteinMPNN alone. We used PartialCraft to hallucinate two backbone sets against PD-L1, IL-7Rα and IFNAR2: one with an additional loss penalising structural aggregation propensity, the other with the default BindCraft losses. We then decoded each set with both default ProteinMPNN and ProteinMPNN with the surface hydrophobicity bias from the sequence-only experiment, producing four conditions:

1. Structural loss with biased ProteinMPNN;
2. Structural loss with default ProteinMPNN;
3. Default BindCraft losses with biased ProteinMPNN;
4. Default BindCraft losses with default ProteinMPNN

### Stochastic in silico filters predict in vitro success better in combination

To compare *in silico* filters against in vitro binding outcomes, we used 3,760 *de novo* binder designs from six studies curated by Overath et al. (Overath et al. 2025), whose composition is described in **Supplementary Table 23**. Notably, 6 putative binders were missing from their data deposit and their GitHub repository and could not be recovered. Additionally, there were 91 sequences with no input structure associated, but we were able to extract their binder sequences from a results table within the data deposit. Binding definitions were not standardised across studies with different thresholds and assays used, for example a biolayer interferometry K_D_ below 10,000 nM vs a yeast display Sc_50_ below 4,000 nM.

We scored each design with four separate protein design tools. AF2 was run with an initial guess, in which the supplied structure is converted to AlphaFold atom positions and used to initialise the previous-recycle positions in place of the usual zeros, with a reduced number of extra MSA sequences to speed up inference. PyRosetta scoring from BindCraft and BindCraft2 were called directly from functions within both tools. Boltz-2 (v2.2.1) was run with one diffusion sample, three recycling steps, 200 sampling steps and no potentials. To evaluate the predictive accuracy of the filters, we applied the following four filters which constitute the current “standard” filters within *de novo* binder design:

a. the AF2-IG filter established by Watson *et al* (**Supplementary Table 2**)
b. the Boltz-2 filter (**Supplementary Table 4**);
c. the BindCraft filter (**Supplementary Table 3**);
d. the BindCraft2 filter (**Supplementary Table 13**).

A design was accepted by a filter only if it met every individual threshold of that filter. BindCraft does not seed PyRosetta, so its PyRosetta scoring is inherently stochastic. Each relaxation therefore returns a slightly different structure and physics scores, so the same design can pass a filter criterion in one replicate and fail it in the next. To determine the extent of this stochasticity, we scored each design with PyRosetta ten times independently, producing 37,600 independent scorings across the 3,760 designs of Overath et al. Rosetta was initialised with BindCraft’s default settings, with one default relax repeat and a 200-iteration cap on the minimiser.

We searched for filter rules that pick out real binders in the Overath et al. 2025 meta-analysis: 3,669 designs, 394 of which bound in the lab, across 15 targets. We searched threshold rules for 75 metrics; we tested all one- and two-term rules and searched three-term rules greedily. For each metric we tried thirteen thresholds, from the 2.5^th^ to the 97.5th percentile. To find a high sensitivity metric, we searched for the highest sensitivity at precision greater than or equal to 21.5%. We split the data by target. Binder rates range from 2.4% to 57.3% between targets. We held out each of the 15 targets in turn and selected the threshold on the other 14 and then applied that rule to the held-out target and combined all 15 rounds into one score. Using both scores, we then picked the thresholds and filters which had the highest precision or sensitivity.

### Code and analysis

ChimeraX was used to render all protein structure images (Meng et al. 2023). All statistical analysis was conducted using python with scipy and statsmodels. Figures were rendered with matplotlib and seaborn. To build PartialCraft, we used BindCraft and ColabDesign (Ovchinnikov et al. 2025; Pacesa et al. 2025). This built upon AF2, AlphaFold-Multimer, ProteinMPNN, JAX and DSSP (Kabsch and Sander 1983; Bradbury et al. 2018; Evans et al. 2021; Jumper et al. 2021; Dauparas et al. 2022). To predict binder-target complexes we used Boltz-2 and AF2 (Evans et al. 2021; Jumper et al. 2021; Passaro et al. 2025). To benchmark PartialCraft, we used RFdiffusion3, BoltzGen, and BindCraft (Pacesa et al. 2025; Stark et al. 2025; Butcher et al. 2026).

## Acknowledgements

We thank all members of the Williams, Solomon, Silke and Lucet laboratory members for helpful discussions. This work was supported by resources and services provided by the National Computational Infrastructure (NCI), funded by the Australian Government. Development and evaluation of software was also performed on the Walter and Eliza Hall Institute (WEHI) Milton HPC infrastructure. We would like to thank Dr. Julie Iskander, Head of WEHI Research Computing Platform, and her team for helpful discussions and assistance with Milton. We would like to thank Anthropic for the donation of cloud computing credits.

## Data and Code availability

PartialCraft (https://github.com/HardyLaboratory/PartialCraft), NudgeMPNN (https://github.com/HardyLaboratory/NudgeMPNN), and ProteinDJ (https://github.com/HardyLaboratory/proteindj) are all available on GitHub. All code for the analysis of data is available on GitHub upon request. All seeds and sequences for benchmarking which were used to run experiments are available on request. All data is available in Supplementary Data

## Author Contributions

Conceptualization: B.S, D.S, S.J.W, J.M.H. Formal analysis: B.S, D.S, S.J.W, J.M.H.

Funding acquisition: B.S, S.J.W, J.M.H, I.S.L, J.S. Software: D.S, B.S, J.M.H.

Investigation: D.S, B.S. Methodology: D.S, B.S.

Project administration: B.S, J.M.H. Supervision: B.S, J.M.H, I.S.L, S.J.W, J.S.

Visualization: B.S, D.S.

Writing – original draft: D.S, B.S, J.M.H.

Writing – review & editing: B.S, D.S, S.J.W, J.M.H, J.S, I.S.L.

## Generative AI acknowledgement

During preparation of this manuscript, the authors used Anthropic’s Claude (Opus 5.5) to assist in software development, the production of code, and refinement of the original draft. The authors reviewed and verified all content, results and methods and take full responsibility for the manuscript.

