## SupplementaryData for "Partial and modular design of protein binders with PartialCraft": PartialCraft_SupplementaryData.pdf

### Supplementary Material

#### Supplementary Figures

**Supplementary Figure 1: Partial hallucination fixes selected segments and restrains their geometry**. **(A)** The target (grey) with an input chain, showing kept segments S1–S3 (blue, green and purple). Kept segments are joined by rebuilt linkers (orange), giving a 46-residue binder from a 114-residue chain. **(B)** Distogram restraint loss. Cross-entropy for all residue pairs (`dgram_cce`) is multiplied by the pair mask, so only pairs in which both residues have input coordinates are scored. Representation is illustrative only.

**Supplementary Figure 2: Trajectory-end ipTM (left) and mean-pooled ipSAE (right) by interface loss objective at BindCraft's default weight of 0.05 for HER2,** IL-7Rα, **and PD-L1 (n = 156).** Boxes are IQR and white line is the median. Whiskers are 1.5× IQR. Medians are separated by 0.010 (ipTM) and 0.015 (ipSAE) against IQRs near 0.17 and 0.21. The dashed line is BindCraft's acceptance threshold, ipTM ≥ 0.5.

**Supplementary Figure 3: A persistent compilation cache removes recurrent JAX compilation from BindCraft runs. (A)** Mean time per design by stage category, with the compilation cache disabled and enabled (16 trajectories). **(B)** Total GPU time per design run including backbone generation (solid) and target binder prediction with AF2 and Boltz-2 before filters (80 design runs per target). **(C)** GPU Time spent per design run for targets MCL-1 and BCL-2. Line indicates median time spent (n=10). **(D)** GPU Cost in PartialCraft is decreased when a cached compiled shape is reused and compilation cost is only incurred once. **(E)** Total GPU time per design generated which passes filters (Filter one indicated by outline of bar targets (AF2 pLDDT ≥ 90; Boltz-2 binder RMSD ≤ 3.5 Å; Boltz-2 pDockQ2 ≥ 0.7; Boltz-2 interface pde ≤ 1.0 Å; n=800 designs per target).

**Supplementary Figure 4: Number of final designs differs between methods for five targets and the five design methods (left to right: MCL-1 / BIM BH3, BCL-2 / BAX BH3, KEAP1 / NRF2 ETGE, WDR5 / MLL1 Win, PSD-95 / CRIPT).** (**A**) Total number of trajectories per final design. RFdiffusion3 and BoltzGen output a single design per design run. BindCraft and PartialCraft can discard trajectories early and reattempt and this can be target dependent. The dotted line indicates 1 accepted design per design run (100 design runs per target). **(B)** Accepted designs per counted design run. To ensure equal comparison, eight sequences were generated for each design. BindCraft and PartialCraft were also prevented from discarding sequences to ensure fair comparison between methods (8 designs accepted per target for 800 total designs).

**Supplementary Figure 5: Structural diversity of all designed backbones from an all-against-all TMalign for the binder chain only (MCL-1 / BIM BH3, BCL-2 / BAX BH3, KEAP1 / NRF2 ETGE, WDR5 / MLL1 Win, PSD-95 / CRIPT).** One backbone per design run was used. **(A)** Pairwise TM-score for every method on each target. Points are paired TM scores. The cloud shows a Gaussian kernel density for every paired score. The open dot, thick line and the thin line are the median, interquartile range and 5th to $95^{th}$ percentile respectively. (**B**) Median TM score between two design methods for each target. (**C**) Number of structural clusters based upon TM-score cutoff between targets and designs from a 0.45 to 0.95 cutoff. Structural clusters were calculated by the number of clusters found separated by the respective cutoff. Cutoff steps of 0.01 were used. (**D**) Percentage of designs from a design run for each target which have TM $< 0.9$. Bars indicate the mean of 200 subsamples from 100 designs is shown and the $2.5^{th}$ to $97.5^{th}$ percentile is shown by the black line.

**Supplementary Figure 6: Seeded designs rarely leave the initial seed of the fold**. (**A**) TM-score of each delivered seeded backbone against the seed it started from, against the other seeds the same arm used, of every unseeded backbone against those same seeds. Points are individual pairs; the horizontal line is the median and the vertical bar a 95% bootstrap percentile interval on that median from 10,000 resampled backbones. (**B**) Median TM score between seeded, unseeded and RFdiffusion designs. The RFdiffusion designs are the set of designs which were used to seed PartialCraft.

**Supplementary Figure 7: A shift made during hallucination is lost when ProteinMPNN redesigns the sequence. (A)** Structural surface hydrophobicity at loss weight 1.0 **(B)** Spatial aggregation propensity. The SAP term lowers the worst patch outside the interface but raises it on the interface, so the overall binder is worse across both stages.

**Supplementary Figure 8: Three modes of composition bias for ProteinMPNN.** All act through a per-position bias added to ProteinMPNN scoring. **(A)** *penalise* and *profile* are precomputed and read from a fixed table; *band* is recomputed at each decoding step from the sequence written so far (strip; amber marks the position being decoded), which is why it alone needs a modified sampler. **(B)** The band test: the target interval is scaled by the fraction of the chain written, reaching its full width (here −6 to −2 e at pH 7.4) only at completion; inside it no bias is applied, outside it a directional bias closes the gap, growing with the miss and then saturating. **(C)** Both precomputed tables are a per-position weight column times a term of twenty columns — a single reused row for *penalise*, a row per position for *profile*; the bar gives the sign. **(B)** and **(C)** are illustrative schematics only. For example, the grids in **(C)** are reduced to 6 amino acids and 3 positions whereas they are 20 × L (binder length in NudgeMPNN).

**Supplementary Figure 9: Dual structure-sequence reduces SAP no more than sequence bias alone and reduces quality of designs.** **(A)** Distribution of total SAP on each sequence for each of the variants tested. Median total SAP was 5.69 with default settings, 4.59 under the sequence bias, 5.16 under the structural loss alone and 4.43 under dual for the dual structure-sequence set. **(B)** Percentage of designs passing BindCraft’s design filters. **(C)** Scatter plot of SAP for individual designs under each condition. Boxed values are the paired median difference from the control or the median for the control. **(D)** Trajectory outcomes during initial BindCraft generation for each condition. Structural loss lowers acceptance on IL-7Rα (64% to 39%) and PD-L1 (70% to 58%), primarily via designs that exhibit steric clashing either within the putative binder itself or between the binder and the target (“clashing”).

**Supplementary Figure 10: Different filters in PartialCraft can be used for different interfaces.** (**A**) Success rates for filters applied on the Overath *et al* dataset. (**B**) Binder success *in vitro* for filter agreement for precision and sensitivity rules, shown as decision rules ranked separately. Rules are nested and the intersection of the rules is taken. Each $n$ refers to the number of designs accepted by the rule intersection. A stricter rule can have a smaller $n$ at higher precision. (**C**) Precision and sensitivity for hydrophobic and polar interface filters using AF2 and Boltz-2. Interfaces were deemed as hydrophobic if there were at least three predicted target contacts which were at least 55.6% made up from non-polar residues (AFILMVWY). Interfaces with at least three contacts and less than 55.6% make-up of the non-polar residues (AFILMVWY) were classified as polar. Each $n$ (grey above) refers to the number of designs accepted by the rule intersection and the percentage is above each bar (black). (**D**) Sensitivity (right, lighter) and precision (left, darker) for specific hydrophobic (purple) and polar (teal) filters applied against binders with putative hydrophobic interfaces (left) and putative polar interfaces (right). Default BindCraft filter is demonstrated in grey as a reference. Bars are a 95% confidence interval from a 10,000-draw bootstrap. The dotted line indicates the percentage of wet lab binders in the total designs for each class. (**E**) Filter application against different targets in the Overath *et al.* dataset (left). The rate of acceptance of all designs (binders and non-binders) is shown for each filter for each target. The total designs and number of wet lab binders per target is shown at the bottom of each column. Total count of targets a filter accepts at least one design of (light green) and correctly accepts at least one wet-lab binder (dark green).

**Supplementary Figure 11: BindCraft2 Filters improve precision in combination with BindCraft filters. (A)** Success rates for the filters from different design algorithms applied to the Overath *et al*. binder set. Right side of panel A reproduced from Figure 6 for readability **(B)** Binder success in vitro for filter agreement, shown as decision rules ranked separately by precision and by sensitivity. Rules are nested, so $n$ refers to the number of designs a rule accepts rather than a disjoint group, and a stricter rule can have a smaller $n$ at higher precision.

### Supplementary Tables

**Supplementary Table 1:** PartialCraft filters used for benchmarking against different algorithms.

| Term | Threshold |
| --- | --- |
| Binder pLDDT AF2 | ≥ 90 |
| Binder RMSD Boltz-2 | ≤ 3.5 Å |
| pDockQ2 | ≥ 0.7 |
| Interface pde | ≤ 1.0 Å |

**Supplementary Table 2**: AF2-IG filters. A design must fulfill every threshold individually in order to pass.

| Term | Threshold |
| --- | --- |
| Interface pAE (predicted aligned error) | < 10 |
| Binder RMSD (root-mean-square-deviation) | < 1.0 Å |
| pLDDT total | ≥ 80 |

**Supplementary Table 3:** BindCraft filters. A design must fulfill every threshold individually in order to pass.

| Term | Threshold |
| --- | --- |
| pTM | ≥ 0.55 |
| ipTM | ≥ 0.5 |
| pLDDT | ≥ 0.8 |
| ipAE | ≤ 0.35 |
| Binder_pLDDT | ≥ 80 |
| Binder_RMSD | ≤ 3.5 Å |
| Hotspot_RMSD | ≤ 6 Å |
| ShapeComplementarity | ≥ 0.6 |
| dG | ≤ 0 |
| dSASA | ≥ 1 |
| n_InterfaceHbonds | ≥ 3 |
| n_InterfaceResidues | ≥ 7 |
| Binder_Loop% | ≤ 90 |
| Binder_Energy_Score | ≤ 0 |
| Surface_Hydrophobicity | ≤ 35 |
| n_InterfaceUnsatHbonds | ≤ 4 |
| InterfaceAAs (lysine) | ≤ 3 |
| InterfaceAAs (methionine) | ≤ 3 |

**Supplementary Table 4**: PartialCraft’s Boltz-2 orthogonal filter. We devised this filter in order to test whether Boltz-2 predicts wet-lab binder success more independently than AF2/AF3, which are used by BindCraft to hallucinate protein binders.

| Term | Threshold | Source |
| --- | --- | --- |
| pTM | > 0.5 | Zhu et al (Zhu et al. 2023) |
| pDockQ2 | > 0.23 | Zhu et al; mirrors the CAPRI acceptable band of DockQ > 0.23 |
| **ipTM** | >0.8 | |
| **ipSAE_min** | >0.5 | |
| **Complex ipDE** | <1Å | |

**Supplementary Table 5**: The PartialCraft sensitivity-first filter fitted from the 3,669 designs of Overath et al. Every term is an AF2 value. The held-out sensitivity is the leave-one-target-out estimate of 61.4%, not the in-sample 63.2%. A design must fulfill every threshold individually in order to pass.

| Term | Threshold |
| --- | --- |
| ipAE | ≤ 0.838 |
| ipTM | ≥ 0.104 |
| pLDDT | ≥ 0.764 |

**Supplementary Table 6**: The PartialCraft precision-first filter. Thresholds were fitted on the 3,669 designs of Overath et al. Surface hydrophobicity here is on a 0–1 scale. A design must fulfill every threshold individually in order to pass.

| Term | Threshold |
| --- | --- |
| Surface_Hydrophobicity (0–1 scale) | ≤ 0.238 |
| Interface_BuriedArea | ≥ 968 $Å^2$ |
| ipAE | ≤ 0.632 |

**Supplementary Table 7**: The PartialCraft hydrophobic-interface filter. The filter can be applied to putative hydrophobic interfaces where there are at least three target contacts which are at least 55.6% made up from AFILMVWY. Every term is an AF2 value. A design must fulfill every threshold individually in order to pass.

| Term | Threshold |
| --- | --- |
| pLDDT | ≥ 0.8 |
| ipAE | ≤ 0.35 |
| Interface_Residues | ≥ 7 |
| Binder_Free_Cysteines | ≤ 0 |
| Interface_BuriedArea | ≥ 800 $Å^2$ |

**Supplementary Table 8**: The PartialCraft polar-interface filter. The filter can be applied to putative polar or charged, defined as at least three target contacts of which fewer than 55.6% are AFILMVWY. A design must fulfill every threshold individually in order to pass.

| Term | Threshold |
| --- | --- |
| pLDDT | ≥ 0.8 |
| ipAE | ≤ 0.35 |
| Interface_Residues | ≥ 7 |
| Binder_Free_Cysteines | ≤ 0 |

**Supplementary Table 9**: The hydrophobic-interface AF2 and Boltz-2 Filter. A design must fulfill every threshold individually in order to pass.

| Term | Threshold |
| --- | --- |
| Boltz-2 ipTM | ≥ 0.8 |
| Boltz-2 pDockQ2 | ≥ 0.23 |
| Interface_Residues | ≥ 7 |

| Term | Threshold |
|---|---|
| Binder_Free_Cysteines | ≤ 0 |
| Interface_BuriedArea | ≥ 800 $Å^2$ |

**Supplementary Table 10**: The polar-interface filter rebuilt on Boltz-2. A design must fulfill every threshold individually in order to pass.

| Term | Threshold |
|---|---|
| Boltz-2 ipTM | ≥ 0.8 |
| Boltz-2 pDockQ2 | ≥ 0.23 |
| Interface_Residues | ≥ 7 |
| Binder_Free_Cysteines | ≤ 0 |

**Supplementary Table 11**: The Boltz-2 and AF2 precision filter. Thresholds were found by grid search on the 3,669 designs of Overath et al., which is why they carry six significant figures; its 65.9% precision is in sample and the leave-one-target-out estimate is 62.2% on 45 designs. A design must fulfill every threshold individually in order to pass.

| Term | Threshold |
|---|---|
| Boltz-2 ipTM | ≥ 0.948992 |
| Boltz-2 pDockQ | ≥ 0.35438 |
| Interface_Residues | ≥ 4 |

**Supplementary Table 12**: The PartialCraft filter. A design must fulfill every threshold individually in order to pass.

| Term | Threshold |
|---|---|
| Boltz-2 ipTM | > 0.9 |
| Boltz-2 pDockQ | ≥ 0.35 |
| Boltz-2 pDockQ2 | ≥ 0.23 |
| Boltz-2 Complex ipDE | ≤ 2.0 |
| Boltz-2 Interface pAE | ≤ 10 |
| Interface_Residues | ≥ 4 |

**Supplementary Table 13**: The full set of BindCraft2 filters. A design must fulfill every threshold individually in order to pass.

| Term | Threshold |
|---|---|
| Unbound_Binder_pLDDT | ≥ 0.8 |
| pTM | ≥ 0.55 |
| ipTM | ≥ 0.7 |
| ipAE | ≤ 0.35 |
| Backbone_Clashes | ≤ 0 |
| Interface_Residues | ≥ 7 |

**Supplementary Table 14:** Implementation details for each of the four ProteinMPNN bias modes.

| Mode | Description | When is the bias calculated? | ProteinMPNN sampler | Limitations |
|---|---|---|---|---|
| **Penalise mode** | Before decoding begins, a penalty is calculated for every combination of position and amino acid and supplied to the sampler as a fixed table. These penalties are subtracted from the ProteinMPNN scores, so an amino acid that carries more of the targeted property becomes less likely at positions with a high weight. The table is computed once from the backbone geometry and does not change as the sequence is written. This mode is only effective when a desired property is a function of individual residues. | Once, from the backbone itself. | Unmodified | Biases only when the property depends on individual amino acids. |
| **Band mode** | At each decoding step, the running total of the property over the residues placed so far is compared with the target interval multiplied by the fraction of the chain written. If the running total lies outside, amino acids that move the total away from the interval are penalised and those that move it back are favoured, in proportion to their contribution to the property. The bias increases with the distance from the interval up to a fixed maximum. Fixed amino acid positions contribute to the calculated property but are obviously not biased. As this bias is a function of the residues already placed, the bias matrix is recomputed at every step. | Every decoding step. | Modified; exposes partial sequence | Requires property to be calculable as a running total. |
| **Profile mode** | Before ProteinMPNN decoding begins, ESM-2 is run on the hallucinated binder sequence once per position, with that position masked. Each run returns the log-probability of each of the twenty amino acids at the masked position. The table is multiplied by a user-set weight and added to the ProteinMPNN scores, so amino acids with a higher log-probability (i.e. those considered by ESM-2 to be more natural) at a position are favoured at that position. The table is computed once and held fixed. | Once, from the initial sequence. | Unmodified. | Cannot consider interactions between positions. |
| **Motif mode/** | The mode penalises short patterns of neighbouring residues, each defined as a set of allowed amino acids at fixed offsets from one another. At each decoding step, the sampler checks, for every amino acid, whether placing it at the current position would complete a disfavoured pattern and then penalises those amino acids that would complete the motif. As amino acid positions are decoded in a random order by ProteinMPNN, the penalised member is whichever one is placed last. | Every decoding step. | Modified; exposes partial sequence. | Can only bias a short, fixed pattern of recurring residues. |

**Supplementary Table 15**: Individual structure and sequence conditions for the dual structure-sequence experiment. The combination of sequence and structural losses produces a total of 4 different variants.

| Condition | Hallucination type | Sequence design type |
|---|---|---|
| **Control** | Default BindCraft loss | Default ProteinMPNN |
| **Sequence bias** | Default BindCraft loss | Surface hydrophobicity bias (weight 3.0) |
| **Structural bias** | Exposed surface-mass loss, weight 0.1 | Default ProteinMPNN |
| **Structural-sequence bias** | Exposed surface-mass loss, weight 0.1 | Surface hydrophobicity bias (weight 3.0) |

**Supplementary Table 16:** The three protein targets used in the ProteinMPNN developability bias experiment.

| Target | Construct | Hotspots | Backbones | Binder length (min–median–max) |
| --- | --- | --- | --- | --- |
| **PD-L1** | 5O45 chain A, 17–131 | A56, A115, A123 | 143 | 60–75–100 |
| **IL-7Rα** | 3DI3 chain B, 17–209 | B58, B80, B139 | 134 | 60–79–100 |
| **IFNAR2** | 2LAG chain B, 8–110 | 52, 80, 82, 84, 96, 98 | 120 | 62–77–100 |
| **Total** | | | 397 | 60–78–100 |

**Supplementary Table 17:** Bias term configurations for the ProteinMPNN developability bias experiment.

| Condition | Property | Mask | Mode | Tested weights |
|---|---|---|---|---|
| **Control** | – | – | – | – |
| **Oxidation** | oxidation | exposed | penalise | 3.0 |
| **Charge** | charge | non-interface | running band −6.0 to −2.0 e pH 7.4, side chains only, scale 5.0 | 3.0 |
| **Motifs** | labile motifs, all three classes | – | context kernel | 2.0 |
| **Naturalness** | ESM (esm2_t33_650M_UR50D) | all | profile | 0.3 |
| **Hydrophobicity, ⅓** | hydrophobicity | exposed non-interface | penalise | 1.0 |
| **Hydrophobicity** | hydrophobicity | exposed non-interface | penalise | 3.0 |
| **Four terms, ⅓** | oxidation, charge, hydrophobicity, motifs | per-term settings as in the single-term conditions | Per-term settings as in the single-term conditions | 1.0 / 1.0 / 1.0 / 0.667 |
| **Four terms, full** | oxidation, charge, hydrophobicity, motifs | Per-term settings as in the single-term conditions | Per-term settings as in the single-term conditions | 3.0 / 3.0 / 3.0 / 2.0 |

**Supplementary Table 18:** Developability metrics and the structure/sequence they are calculated on.

| Metric | Definition | Calculated on |
|---|---|---|
| **Surface hydrophobicity** | Fraction of surface residues that are apolar or aromatic (F, W, Y) | FastRelaxed AF2 model of the binder alone (i.e. not the complex) |
| **Interface hydrophobicity** | Percentage of binder residues within 4.0 Å of the target that are A, C, F, I, L, M, P, V, W or Y | AF2 and Boltz-2 models |
| **Methionine and tryptophan** | Number of M and W residues | Sequence |
| **Labile motifs** | Deamidation (NG, NS, NT), isomerisation (DG, DP) and N-glycosylation (N-X-S/T, X not P) sites, counted as in the bias term | Sequence |
| **Naturalness** | ESM-2 pseudo-log-likelihood per residue | Sequence |
| **Isoelectric point** | pH of zero net charge, found by bisecting the titration curve (pH 0 to 14) with Bjellqvist sidechain pKa values and terminal pKa values of 7.5 and 3.55; agrees with Biopython to a median of 0.001 pH | Sequence |

**Supplementary Table 19:** Sequence developability metrics for each of the developability bias variants. Each cell gives the paired within trajectory difference from control for 397 backbones, with the 95% bootstrap interval appearing in parentheses.

| Condition | Surface hydrophobicity (fraction) | Met + Trp (residues/design) | Net charge in target band (pp) | Labile motifs (motifs/design) | ESM-2 PLL (nats/residue) |
|---|---|---|---|---|---|
| **control, absolute** | 0.250 | 2 | 44.1% | 1 | −2.034 |
| **oxidation** | −0.003 (−0.006, 0.000) | −0.72 (−0.81, −0.63) | +1.8 (−1.3, +4.8) | +0.02 (−0.02, +0.05) | n/a |
| **charge** | −0.005 (−0.010, 0.000) | −0.06 (−0.15, +0.03) | +21.4 (+15.1, +27.7) | −0.03 (−0.09, +0.03) | n/a |
| **motifs** | +0.001 (−0.002, +0.005) | 0.00 (−0.05, +0.04) | −1.8 (−4.8, +1.3) | −0.60 (−0.68, −0.53) | n/a |
| **naturalness** | +0.003 (−0.004, +0.009) | +0.09 (0.00, +0.17) | −10.6 (−16.4, −4.8) | −0.09 (−0.16, −0.03) | +0.081 (+0.067, +0.095) |

| Condition | Surface hydrophobicity (fraction) | Met + Trp (residues/design) | Net charge in target band (pp) | Labile motifs (motifs/design) | ESM-2 PLL (nats/residue) |
|---|---|---|---|---|---|
| **hydrophobicity, ⅓** | −0.057 (−0.063, −0.051) | −0.21 (−0.29, −0.13) | −2.0 (−7.6, +3.5) | −0.05 (−0.11, +0.02) | n/a |
| **hydrophobicity** | −0.097 (−0.104, −0.090) | −0.40 (−0.49, −0.30) | −2.5 (−8.6, +3.3) | −0.18 (−0.26, −0.10) | n/a |
| **four terms, ⅓** | −0.062 (−0.069, −0.056) | −0.51 (−0.61, −0.42) | +14.4 (+7.8, +20.9) | −0.39 (−0.46, −0.31) | n/a |
| **four terms, full** | −0.099 (−0.106, −0.091) | −0.75 (−0.86, −0.64) | +22.7 (+16.4, +29.0) | −0.72 (−0.80, −0.63) | n/a |

**Supplementary Table 20:** Putative designs that pass all 18 criteria of the BindCraft filter. The specific criteria that rejected most designs were interface pAE (3062/3573), interface pTM (2888/3573) and hotspot RMSD (2824).

| Condition | Overall | PD-L1 (143) | IL-7Rα (134) | IFNAR2 (120) |
|---|---|---|---|---|
| **control** | 14 (3.5%) | 9 | 5 | 0 |
| **oxidation** | 16 (4.0%) | 9 | 7 | 0 |
| **charge** | 13 (3.3%) | 7 | 6 | 0 |
| **motifs** | 10 (2.5%) | 5 | 5 | 0 |
| **naturalness** | 18 (4.5%) | 11 | 7 | 0 |
| **hydrophobicity, ⅓** | 23 (5.8%) | 13 | 10 | 0 |
| **hydrophobicity** | 24 (6.0%) | 12 | 12 | 0 |
| **four terms, ⅓** | 18 (4.5%) | 12 | 6 | 0 |
| **four terms, full** | 24 (6.0%) | 16 | 8 | 0 |

**Supplementary Table 21:** Acceptance criteria whose pass rate changed significantly under a developability bias. Each change is measured against the unmodified control, paired within the trajectory, after Bonferroni correction for the 18 criteria (threshold $p < 0.0028$).

| Condition | Criterion | Change (pp) | Lost | Gained | McNemar p |
|---|---|---|---|---|---|
| **hydrophobicity** | Surface hydrophobicity | +15.4 | 1 | 62 | $1.4 \times 10^{-17}$ |
| **four terms, full** | Surface hydrophobicity | +15.4 | 2 | 63 | $1.2 \times 10^{-16}$ |
| **hydrophobicity, ⅓** | Surface hydrophobicity | +13.6 | 1 | 55 | $1.6 \times 10^{-15}$ |
| **four terms, ⅓** | Surface hydrophobicity | +12.8 | 3 | 54 | $4.3 \times 10^{-13}$ |
| **four terms, full** | pLDDT | −8.8 | 67 | 32 | $5.6 \times 10^{-4}$ |
| **four terms, full** | Binder RMSD | −7.8 | 56 | 25 | $7.5 \times 10^{-4}$ |

**Supplementary Table 22:** Total SAP on the putative binder for each variant. Paired differences are the median per-trajectory difference from the control, with 95% bootstrap intervals.

| Condition | Median | Paired difference |
|---|---|---|
| **Control** | 5.69 | — |
| **Sequence** | 4.59 | −0.94 (−1.06, −0.76) |
| **Structure** | 5.16 | −0.29 (−0.74, +0.22) |
| **Dual structure-sequence** | 4.43 | −0.97 (−1.70, −0.71) |

**Supplementary Table 23**: Composition of the test dataset. Reproduced from Table 1 of Overath et al (Overath et al. 2025). The sum of all binders is 531 and non-binders is 4079. Similar to Overath *et al*, we excluded the duplicated target rows.

| Source | Target protein name | Target PDB | Target length | Target chains | Binders (#) | Non-binders (#) | Definition of binding |
| --- | --- | --- | --- | --- | --- | --- | --- |
| **Adaptyv Bio R1 & R2 2025 (Cotet et al. 2025)** | EGFR | 6ARU | 621 | 1 | 28 | 406 | BLI measured $K_D$ < 10,000 nM |
| **Bennett et al. 2023 (Bennett et al. 2023)** | LTK | 7NX0 | 301 | 1 | 3 | 30 | $Sc_{50}$ in cell sorting below 4000 nM, some confirmed using BLI |
| | IL10Ra | 1LQS | 207 | 1 | 2 | 20 | |
| | IL2Ra | 1Z92, 2B5I, 3NFP, 2ERJ | 122 | 1 | 6 | 60 | |
| **Cao et al. 2022 (Cao et al. 2022).** | VirB8 | 4O3V | 138 | 1 | 9 | 90 | $Sc_{50}$ below 4000 nM |
| | InsulinR | 4OGA | 150 | 1 | 20 | 97 | |
| | TrkA | 2IFG | 101 | 1 | 9 | 119 | |
| | FGFR2 | 1DJS | 101 | 1 | 193 | 1930 | |
| | EGFR | 1MOX | 157 | 1 | 28 | 406 | |
| | IL7Ra | 3DI3 | 193 | 1 | 38 | 133 | |
| | SARS-CoV2 RBS | 6M0J | 195 | 1 | 9 | 90 | |
| **Watson et al. 2023 (Watson et al. 2023).** | PD-L1 | 7UXO | 115 | 1 | 12 | 83 | Greater BLI response than 50% of the positive control at 10,000 nM binder concentration |
| | IL-7Rα | 3DI2 | 193 | 1 | 38 | 133 | |
| | TrkA | 2IFG | 101 | 1 | 9 | 119 | |
| | InsulinR | 6PXV | 150 | 1 | 20 | 97 | |
| | Mdm2 | 1YCR | 85 | 1 | 55 | 41 | |
| **Johansen et al. 2025 (Johansen et al. 2025).** | Peptide MHC NY-ESO HLA-A*0201 with peptide: SLLMWITQC | 2BNR | 385 (189 for two target chain targets) | 2 – 3 | 43 | 89 | $Log_2FC$ of binder before and after sorting. No single cutoff value. Some binders validated by BLI |
| | Peptide MHC SILSY HLA-A*0101 with peptide RVTDESILSY | AF2 predicted complex | 383 | 3 | 2 | 94 | |
| **Vázquez Torres et al. (Vázquez Torres et al. 2025).** | short-chain α-neurotoxin | 7Z14 | 60 | 1 | 7 | 42 | Yeast display sorting, some binders validated by BLI |
