## Supplementary figures and images for "Partial and modular design of protein binders with PartialCraft"

### SupplementaryFigure1.tif

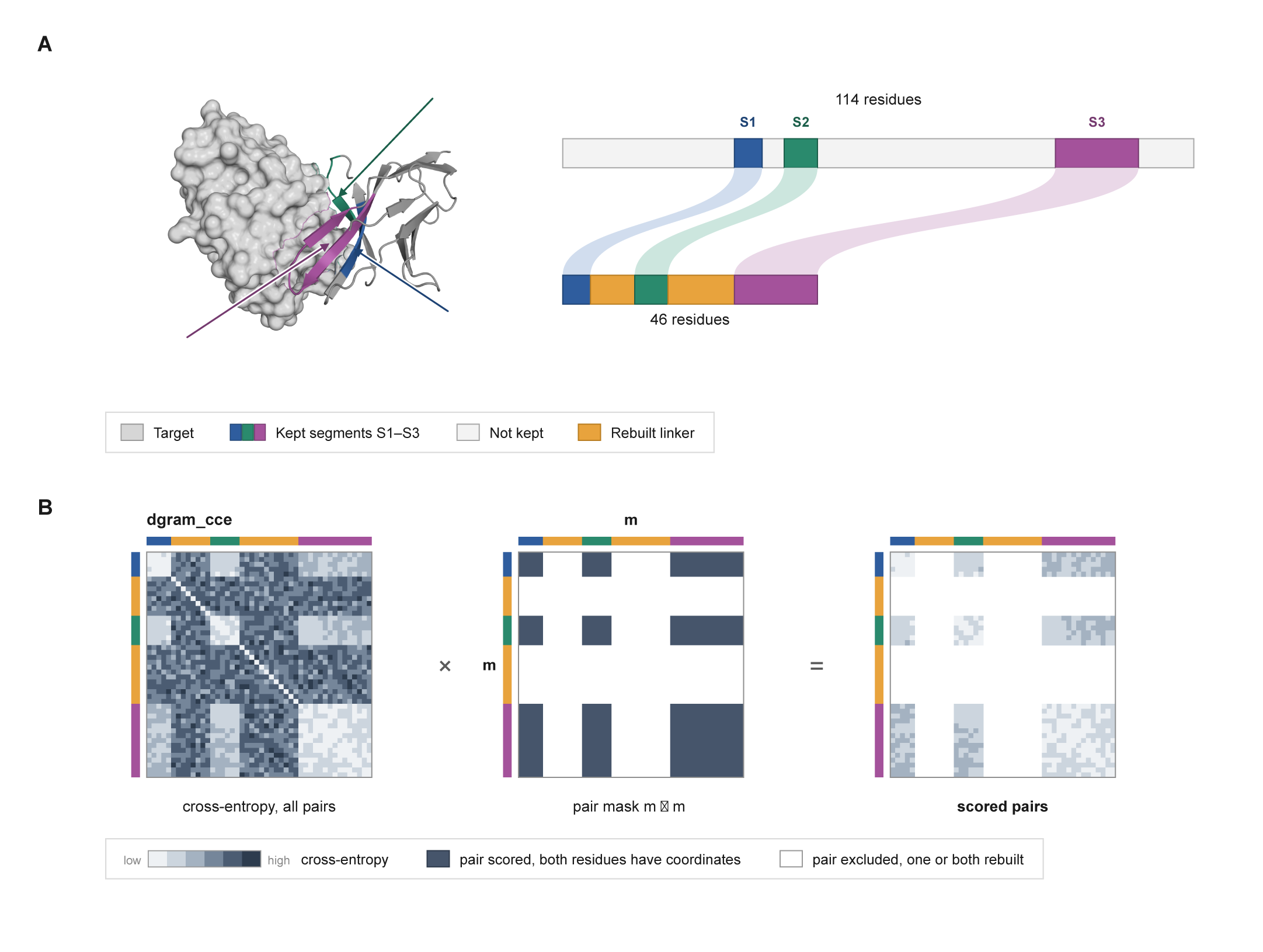

### SupplementaryFigure2.tif

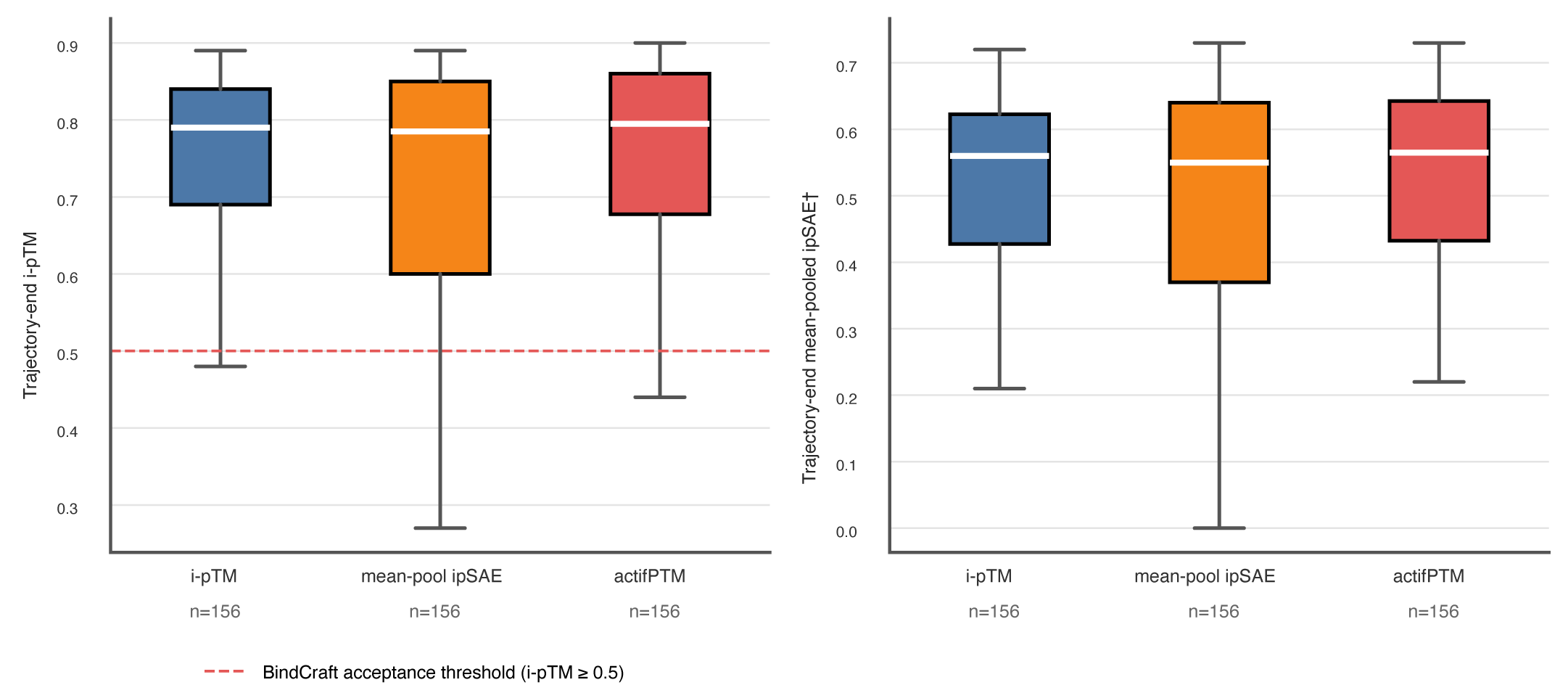

### SupplementaryFigure3.tif

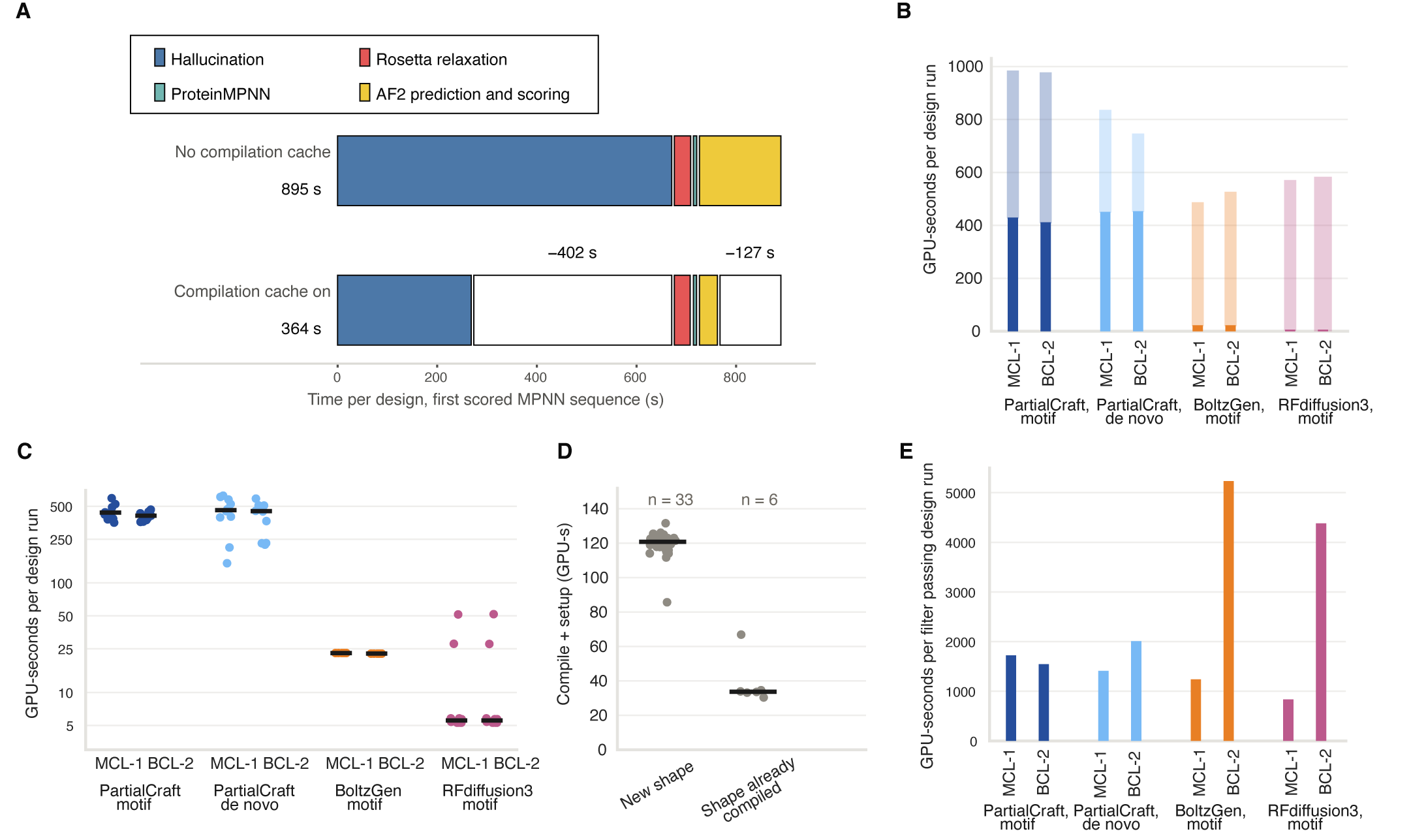

### SupplementaryFigure4.tif

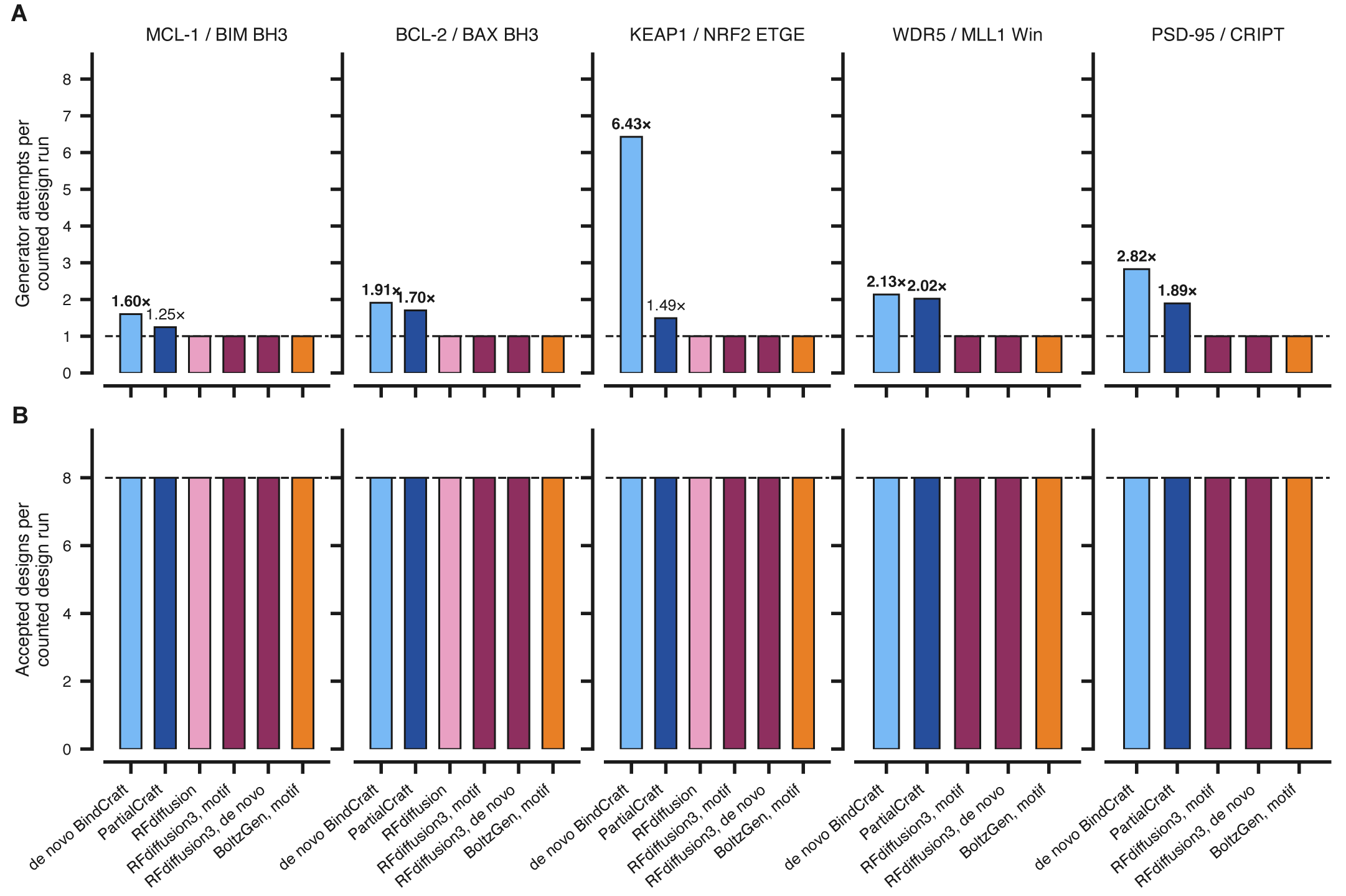

### SupplementaryFigure5.tif

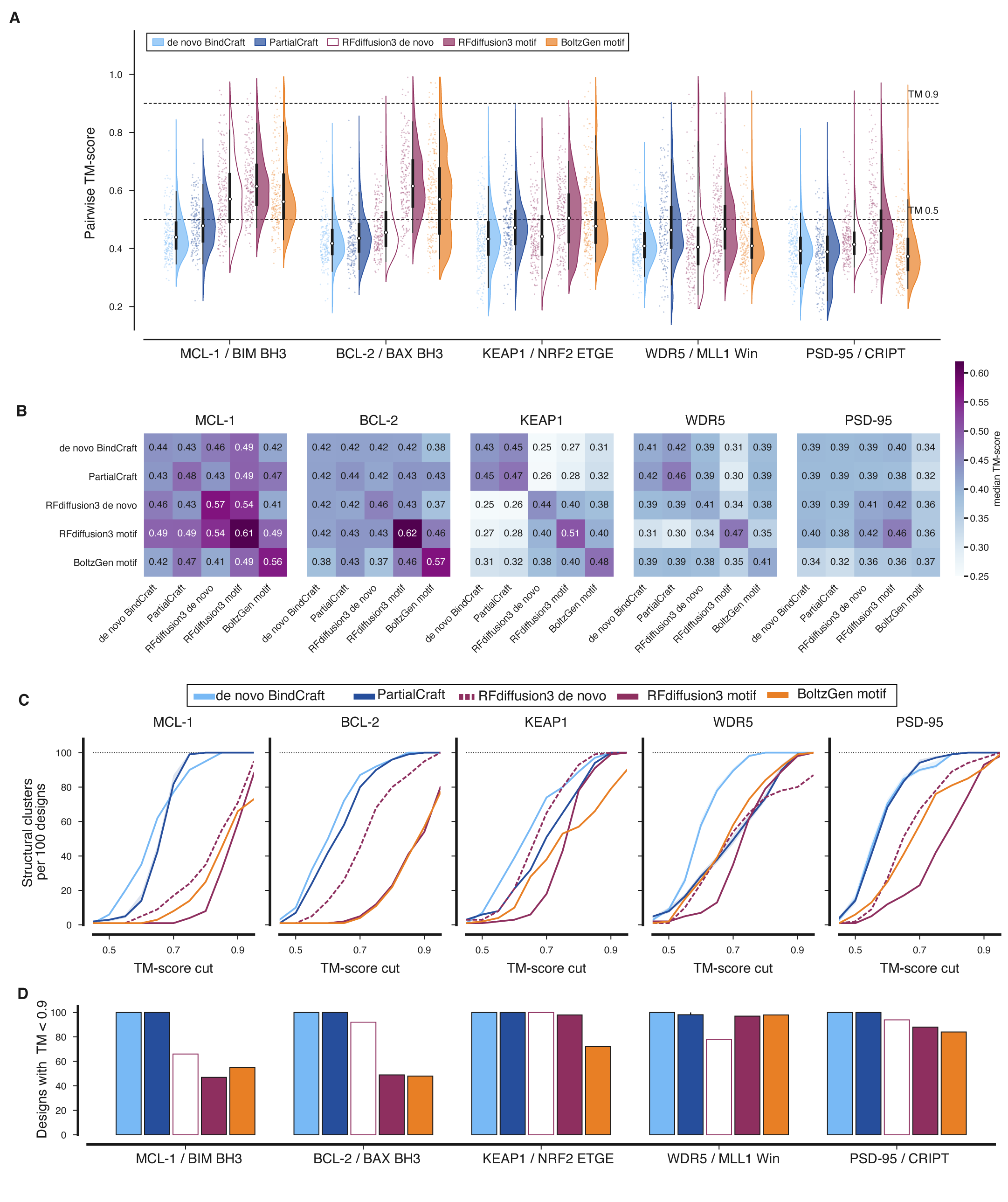

### SupplementaryFigure6.tif

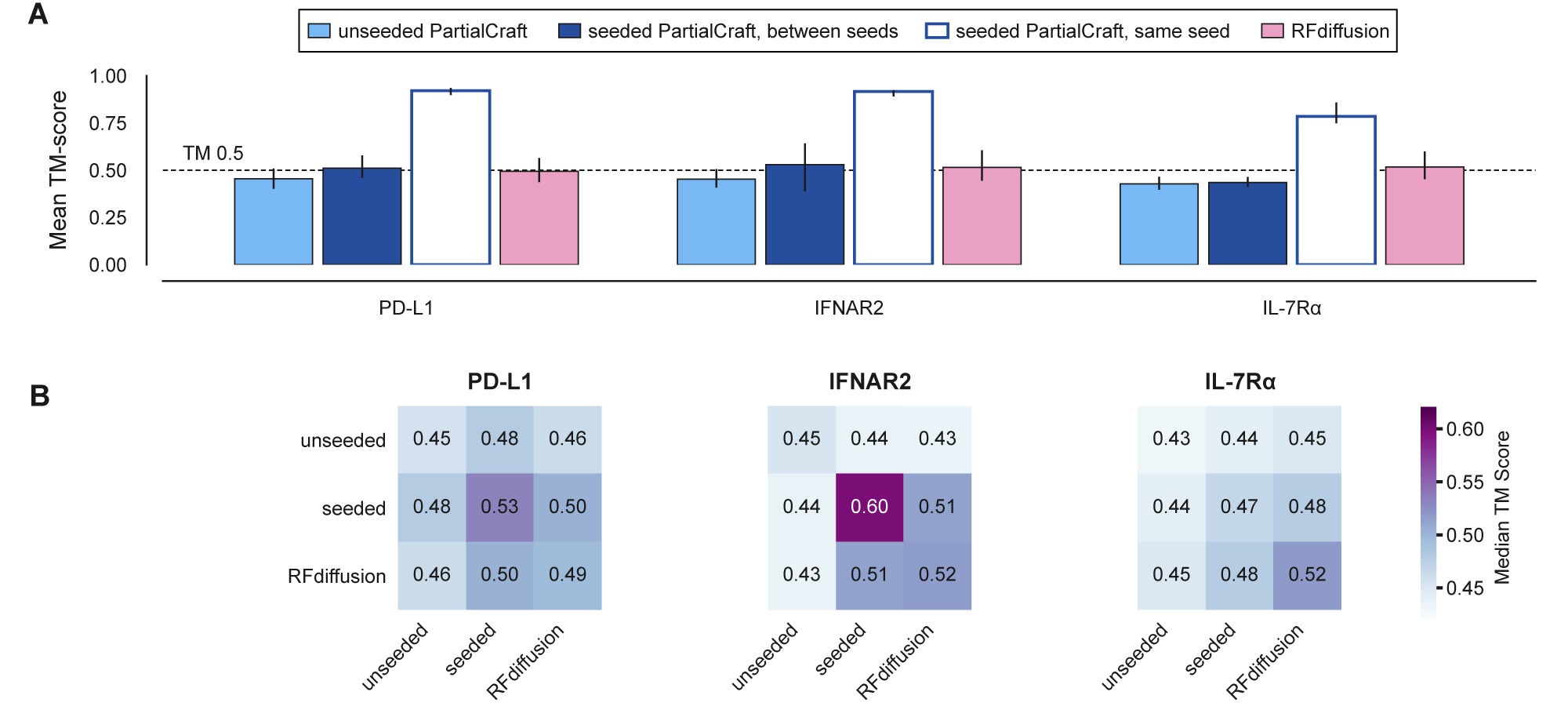

### SupplementaryFigure7.tif

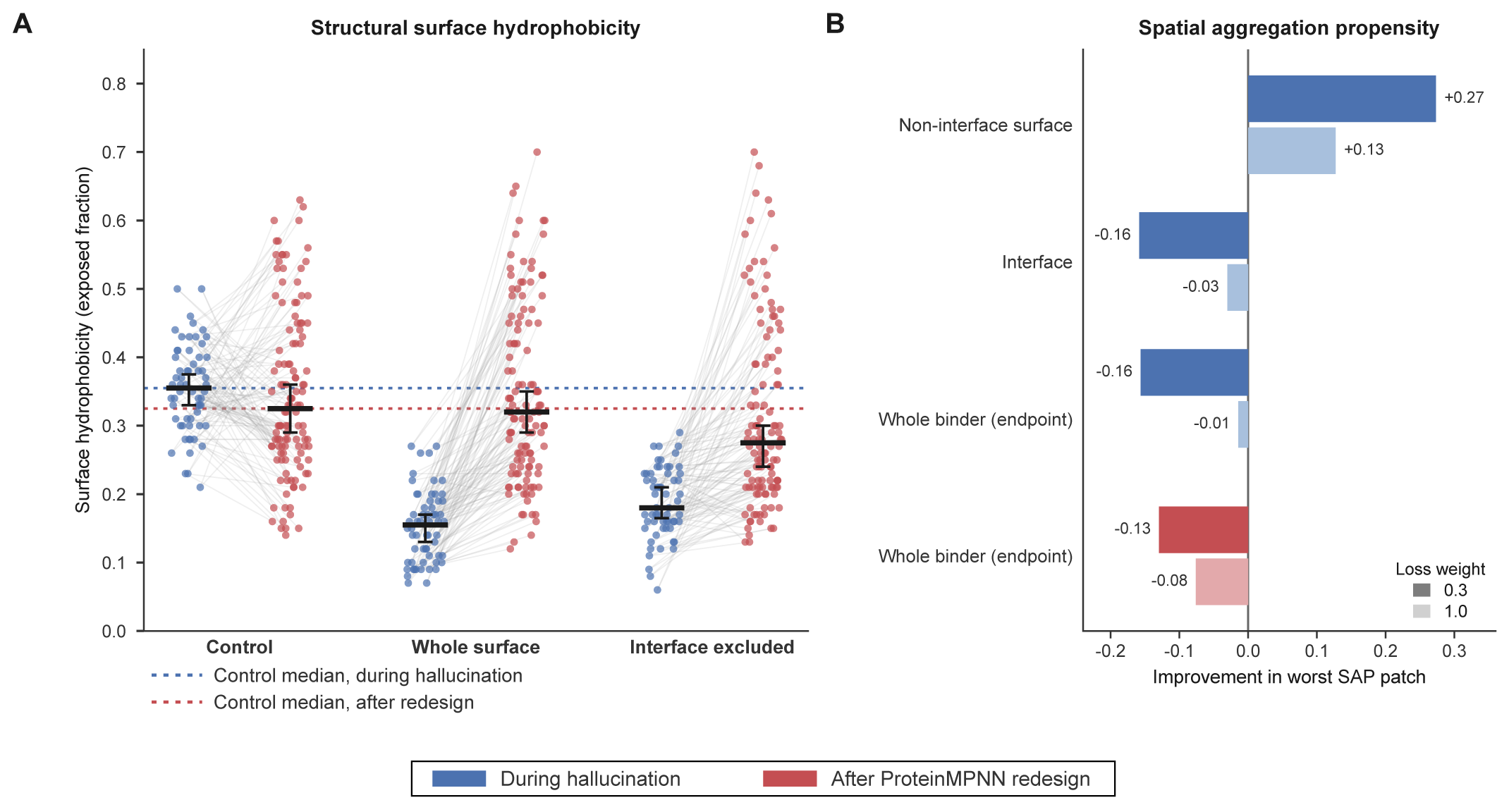

### SupplementaryFigure8.tif

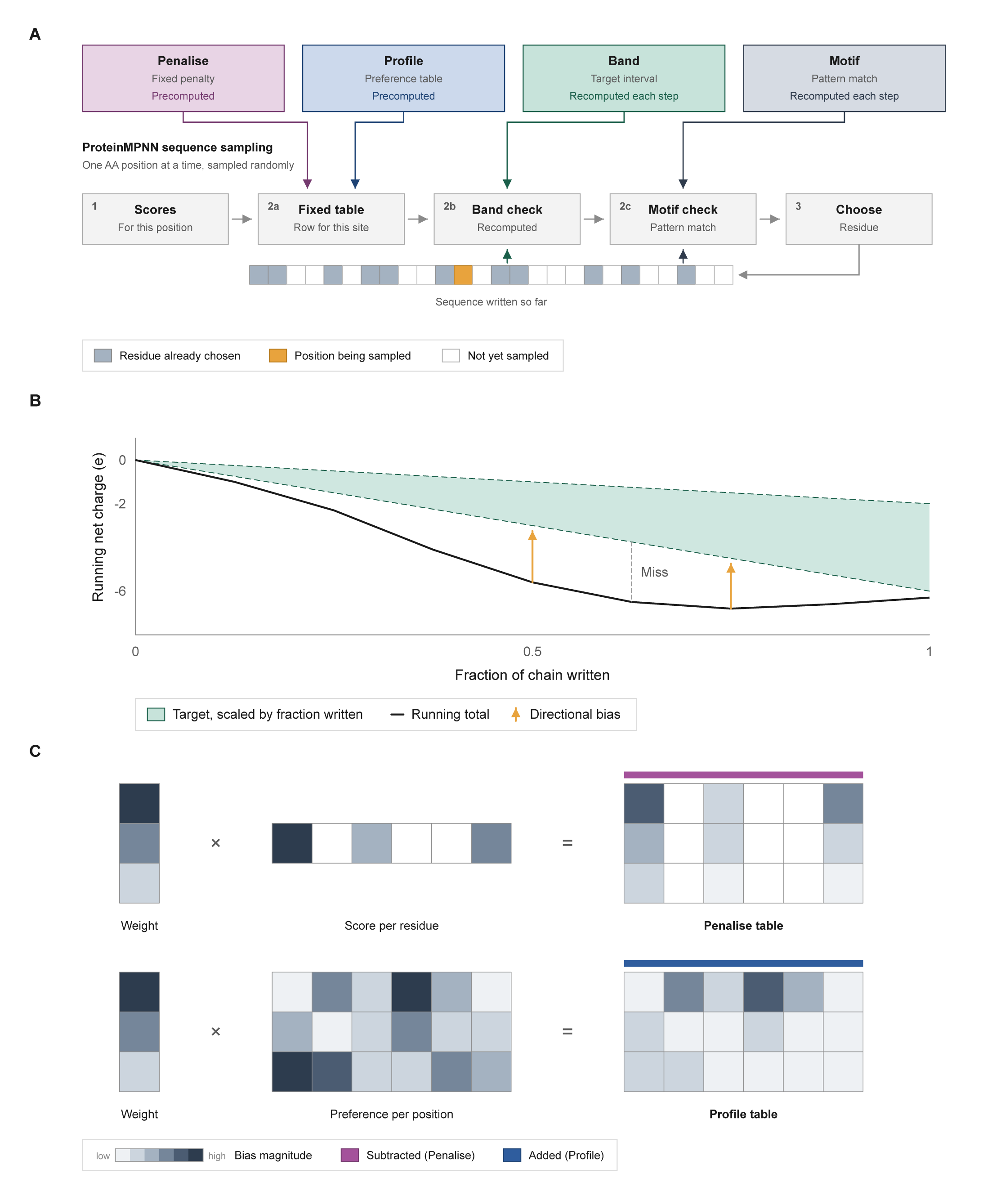

### SupplementaryFigure9.tif

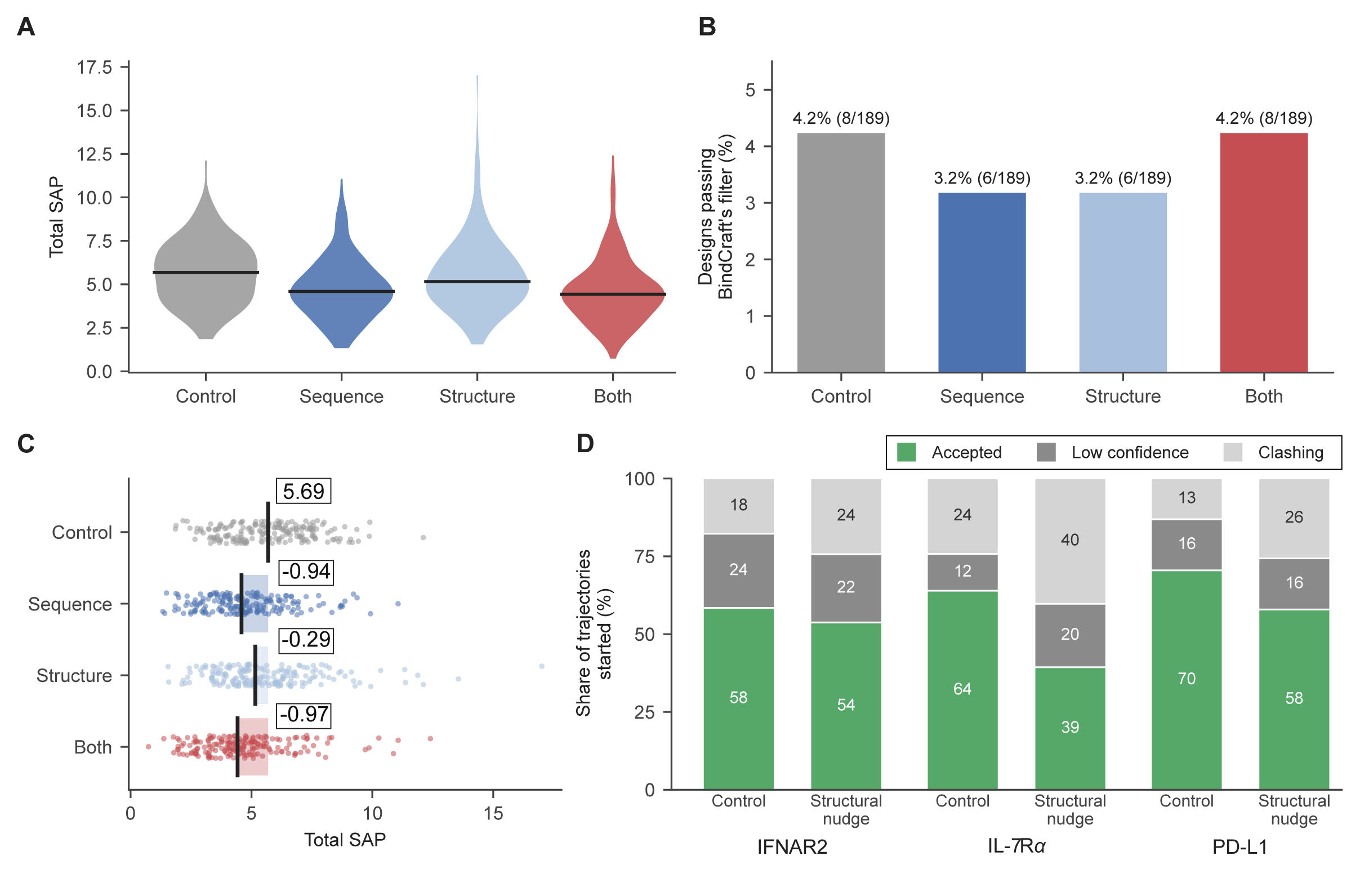

### SupplementaryFigure10.tif

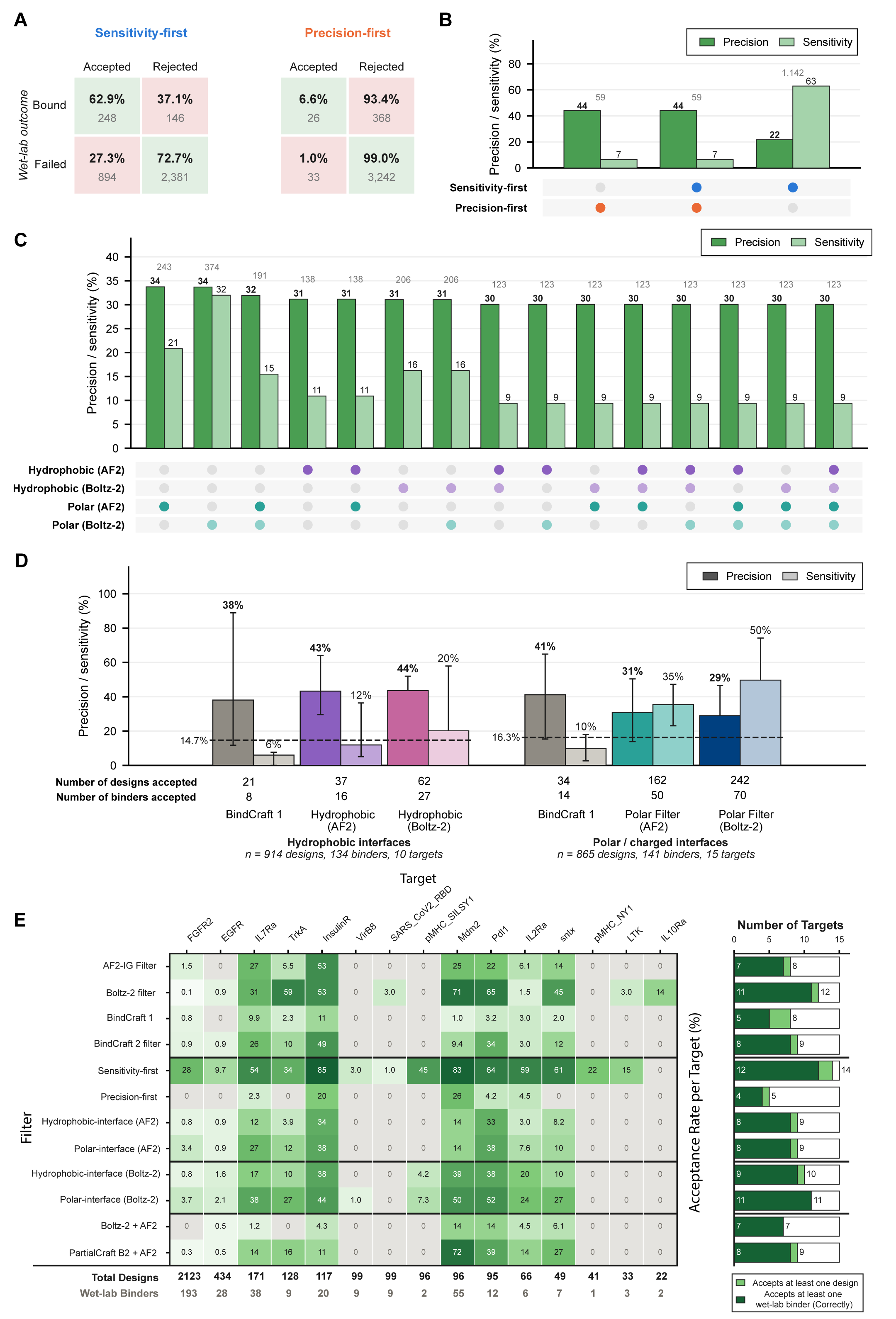

### SupplementaryFigure11.tif

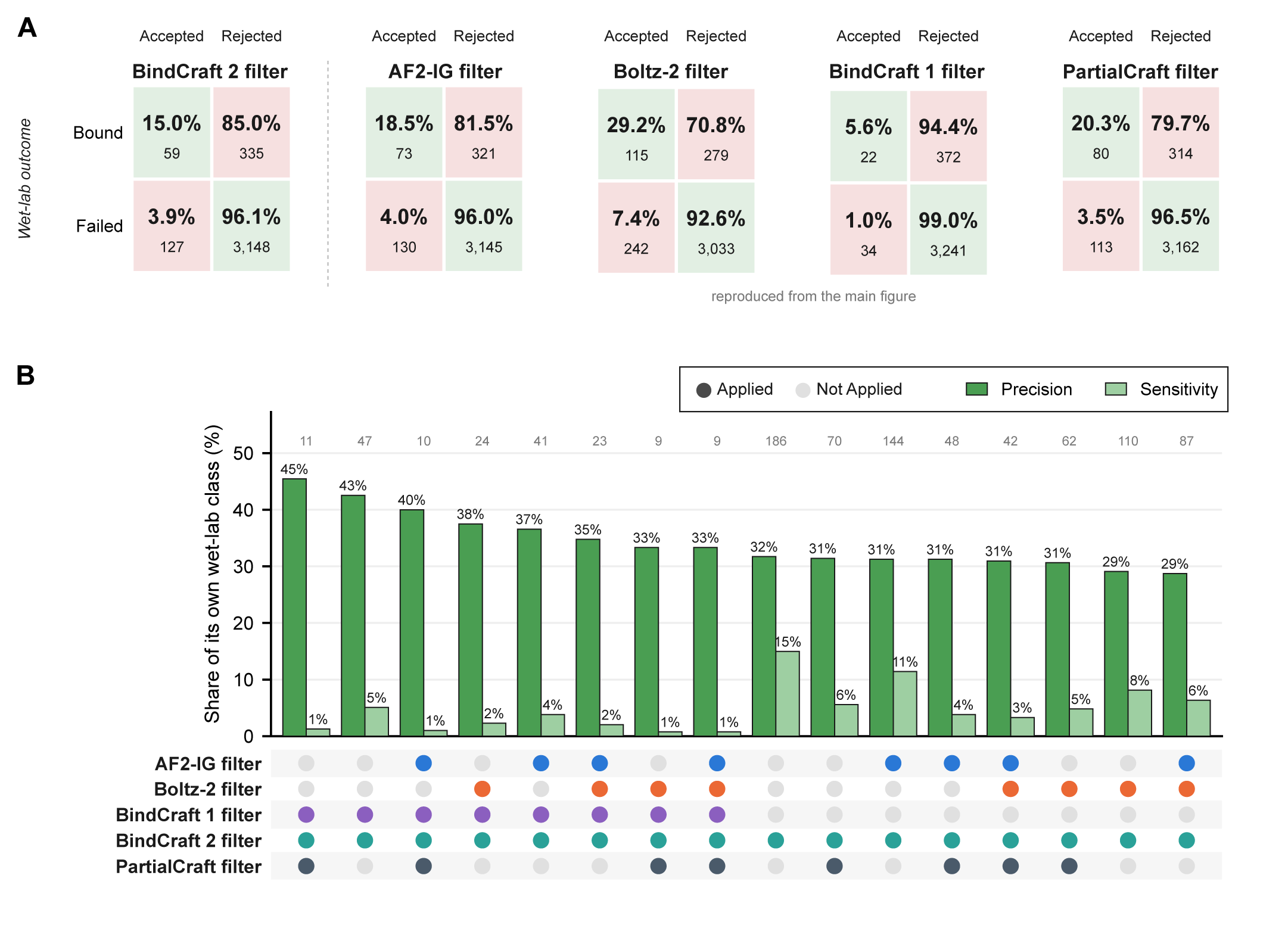
